# How much composition explains depends on how the subset is labelled: marker specificity, label inversion and protocol in a re-analysis of macrophage iron handling in human liver

**DOI:** 10.64898/2026.12.17.774745

**Authors:** Lawrence Billy Vasco Djama, Jeremia Frandy Apitalau

**Author notes:** Corresponding author: Lawrence Billy Vasco Djama, Medical Sciences Program, Faculty of Medicine, Chulalongkorn University, Bangkok 10330, Thailand.

## Abstract

Differences in gene expression across a cell compartment are routinely split into two parts. One reflects shifts in subset abundance, and the other reflects changed expression within subsets. The split, however, is defined relative to a subset whose delimitation has received little scrutiny. In a pre-registered re-analysis of public single-cell and single-nucleus human liver data spanning the steatotic spectrum, cirrhosis and hepatocellular carcinoma (HCC), macrophage iron-handling differences were decomposed twice, with the resident Kupffer-cell subset delimited once by a cluster-level rule and once by an a priori per-cell marker rule. Only one cohort both retained resident Kupffer cells and exhibited a difference distinguishable from zero. In that cohort the composition share of the ferroportin difference was 0.98 (95% donor-bootstrap interval 0.76–1.87) under the cluster rule and 0.55 (0.34–1.41) under the marker rule. Across a post hoc family of fourteen per-cell rules, it ranged from 0.17 to 1.02. Marker specificity governed that range more than granularity did. Rules admitting markers shared with tumour-associated macrophages, VSIG4 foremost, counted tumour macrophages as resident and depressed the share, whereas a per-cell rule requiring either CD5L or TIMD4 reproduced the cluster estimate. Cluster labels fail in a second and opposite way. An exact condition for this failure is derived in terms of the fraction of cells a cluster draws from the contrasted condition, and the condition was met in one cohort and not in another on the same contrast, with the resulting bias running only towards loss. In a CD45-sorted cohort, residency markers were nearly undetectable. There the share was 0.017 and the difference reversed in sign, since a decomposition cannot attribute a difference to a subset absent from the data. The pre-registered biological hypotheses failed in two replication cohorts. Composition shares therefore belong to the labelling rule and the protocol as much as to the tissue. They should be reported as ranges across rules, with their uncertainty, once the presence of the subset has been shown.

## Introduction

Macrophages are central to the balance between the availability of iron and its toxicity, and heme and iron in turn modulate macrophage function (Soares & Hamza, 2016). Iron handling by macrophages has accordingly been advanced as a determinant of outcome in chronic liver disease. In metabolic dysfunction-associated steatohepatitis, resident Kupffer cells have been reported to accumulate iron and to become susceptible to ferroptosis (Zhang et al., 2024). An opposing account holds that embryonic Kupffer cells in the same condition suffer labile iron starvation, with mitochondrial failure as the proximate consequence (K. Wang et al., 2026). The proposed direction reverses again in hepatocellular carcinoma (HCC). There, tumour cells are held to deprive tumour-associated macrophages of iron and thereby to drive them toward an immunosuppressive phenotype (Sun et al., 2021), whilst single-cell analysis has suggested that hepatocyte hepcidin collapses in tumour and that a ferroportin-expressing macrophage subset is lost, disrupting the HAMP-SLC40A1 axis (Hu & Wu, 2021). These accounts disagree in sign. The disagreement has not been settled by returning to the primary transcriptomic record.

Single-cell and single-nucleus transcriptomics are an obvious instrument for doing so. They permit a difference measured across the whole compartment to be partitioned into two distinguishable sources, namely a change in the relative abundance of constituent subsets and a change in expression within those subsets. The partition is classical. Kitagawa (1955) introduced it to demographic rate comparison, and it transfers readily to pseudobulk expression, where the composition term quantifies how much of an observed difference follows from the subsets having been re-weighted and the state term quantifies how much follows from the cells themselves having changed. This distinction carries practical weight. A difference attributable to composition licenses an inference about which cells are present, whereas one attributable to state licenses an inference about regulation within a cell. Therapeutic reasoning that conflates the two will misidentify its target.

The partition, however, is defined relative to a subset, and that subset must be delimited by a labelling rule. Such rules have received markedly less scrutiny than the estimator applied downstream of them. Cluster-level labels are known to be coarse relative to continuous biological variation, and this has motivated neighbourhood-based alternatives to cluster-wise abundance testing (Dann et al., 2022). More recently, clustering has been shown to absorb the phenotype under test, so that cells are assigned to clusters in a manner correlated with the condition being contrasted. Sanchez et al. (2026) characterised this leakage, proposed the adjusted mutual information between cluster and phenotype as a diagnostic for it, and recommended phenotype-independent integration as the remedy. The general problem of inference after clustering on the same data is older still (Zhang et al., 2019). Condition-aware community detection was proposed in the opposite spirit, deliberately favouring clustering solutions whose communities are predominantly of one condition in order to recover sensitivity in abundance testing (Maity & Teschendorff, 2023). It remains unknown whether the prescription from the leakage literature transfers to the composition estimand, and this study addresses that question. The guarantees offered in that literature concern differential expression of genes within clusters. A labelling rule that behaves well for that purpose need not behave well when the task is to quantify how much of a difference composition explains. The nearest result comes from a different setting. Auditing donor-level traits across public blood datasets, Feng (2026) found that the signal attributable to composition grew as the annotation was refined from coarse to fine classes, and concluded that a composition control is under-specified unless the resolution of its labels is stated. Whether resolution is the only axis along which the labels decide the answer was not examined.

Hepatic tissue also imposes two confounders that bear directly on any such quantification. Hepatocyte transcripts pervade the non-parenchymal compartment of dissociated liver, making correction for ambient contamination mandatory (Young & Behjati, 2020), and the genes of the iron panel differ by nearly an order of magnitude in how vulnerable they are to it. The second confounder matters more. Which cells are recovered from liver depends on how the tissue is dissociated and on whether cells or nuclei are profiled (Andrews et al., 2022; Guilliams et al., 2022). The subset whose re-weighting the composition term is meant to capture may therefore be under-represented, or absent, before any analysis begins. In one cohort analysed here, prepared by warm dissociation and CD45 selection, residency markers were nearly undetectable. Any quantitative claim about composition is consequently conditional on evidence that the subset survived the protocol, and such evidence is seldom reported.

The present study is a pre-registered re-analysis of public single-cell and single-nucleus liver data spanning healthy tissue, the steatotic spectrum, cirrhosis and HCC. The iron modules, the hypotheses and the decision rules were fixed in dated documents before the analyses they govern were run, and every registered outcome is reported irrespective of direction. Throughout, two subset definitions are carried in parallel, a cluster-level majority rule and an a priori per-cell marker rule. The principal result is that the composition share belongs to the labelling rule and not to the tissue, and each kind of rule fails in its own way. Examined post hoc across a family of panels and thresholds, the per-cell rule moves the share over most of the unit interval on the same data. That movement follows the specificity of its markers in the contrasted condition. Markers shared with tumour-associated macrophages admit those cells to the resident subset and depress the share, whereas a rule confined to residency-specific markers agrees with the cluster rule. The cluster-level label fails differently, by inversion. An exact condition for the inversion is derived, which depends on the fraction of tumour-derived cells within the cluster. The condition is shown to be met in one cohort and not in another on the same contrast, the resulting bias runs only towards loss, and the sense in which reducing phenotype leakage increases exposure to inversion is made explicit and then tested on semi-synthetic cohorts, where it lowered the share mostly through another route. Shares are accordingly reported as ranges across rules, with donor-bootstrap intervals, and not as single values. The biological hypotheses fared poorly by comparison. The registered replication of the composition account failed in two independent cohorts, so the account survives only as a statement conditional on protocol and not as a property of liver biology.

## Methods

### Study design and pre-registration

This study re-analyses publicly archived human liver single-cell and single-nucleus RNA sequencing data. No new specimens were collected, and the originating investigators were not contacted. Re-analyses of archived data leave unusually wide latitude for analytical choice. Each work package was therefore governed by a dated pre-registration document, written before the analysis it governs, which stated what had and had not been seen at that point and specified the hypotheses, the subset definitions, the statistical tests, the multiplicity correction, and the decision rules to be applied to the outcome. The documents for GSE136103 and GSE149614 were written on 27 November 2026, before their expression matrices were opened. The document for GSE202379 bears the same date, but it was written after macrophage counts and gene detection rates had been seen, though before any module score or group comparison was computed. The document for the composition-state decomposition was likewise written on that date, after subset sizes had been seen and before any decomposition was computed. The first replication was registered on 15 December 2026, before its expression matrix was retrieved. The second followed on 16 December 2026, before any of its files were retrieved. The depth-matching and pooled analyses were specified on 16 December 2026 and the two post hoc analyses on 17 December 2026, each before it was run. There were several deviations from these documents. Each is recorded in a deviation log appended to the relevant pre-registration and is reported in the Results wherever it bears on interpretation, and the pre-registrations and logs are distributed with the analysis code.

Three cohorts were used for the primary analyses. Two others were reserved and pre-registered separately as confirmatory replication cohorts, and they remained unopened until the primary analyses had been completed. The second of these was registered only after the first replication had failed, for the reason set out under Confirmatory replication below.

### Cohorts

Five cohorts were analysed (**Supplementary Table S1**, with full descriptions in **Supplementary Methods S1**). Three served for discovery. GSE202379 comprises single-nucleus sequencing across the MASLD to MASH spectrum in 47 donors (Gribben et al., 2024). In this cohort disease stage is fully confounded with specimen type, as intermediate stages are needle biopsies whilst the extremes are multi-lobe surgical or explant tissue, so every stage-wise comparison is reported alongside a within-biopsy analysis. GSE136103 comprises single-cell sequencing of healthy and cirrhotic liver (Ramachandran et al., 2019). GSE149614 comprises single-cell sequencing of HCC, of which only primary tumour and paired adjacent non-tumour liver from eight donors were used (Lu et al., 2022). The two cohorts reserved for confirmatory replication were GSE245906, consisting of CD45-sorted innate immune cells from ten donors with paired HCC and non-tumour liver (Giraud et al., 2024), and GSE326201, consisting of paired tumour and non-tumour liver without reported immune selection from ten donors with HCC, eight of whom contributed complete pairs (series linked to Neo et al., 2026). For both replication cohorts, only per-donor metadata had been inspected when the replication was pre-registered. A sixth cohort, GSE151530, was examined during selection and excluded as hepatitis C-dominated (Ma et al., 2021).

### Retrieval, count recovery, and quality control

Supplementary matrices were obtained from the Gene Expression Omnibus and verified by archive integrity check. The GSE245906 matrix turned out to hold Seurat log-normalised values and not counts. Ambient correction, counts-per-million (CPM) scaling and unique molecular identifier (UMI) weighting all presuppose counts, so the integers were recovered by inverting the normalisation exactly. Every recovered value lay within 0.01 of an integer (**Supplementary Methods S2**). Where quality control was performed in-house, cells were excluded on standard thresholds of detected features, total counts and mitochondrial fraction, as specified per dataset in the pre-registrations.

### Clustering and subset annotation

For GSE136103, GSE149614 and GSE326201, cells were normalised, scaled and integrated across donors with Harmony before graph-based clustering in Seurat (Hao et al., 2024; Korsunsky et al., 2019). In GSE136103, mononuclear phagocyte clusters were subclustered a second time to resolve Kupffer cells (KC), tissue monocytes (TMo) and scar-associated macrophages (SAM). The authors’ annotation of GSE202379 was used unmodified. For GSE245906 the depositors’ own partition was labelled, which is a logged deviation (**Supplementary Methods S3**).

Clusters were labelled by a comparative lineage rule. For each cell, a score was computed per lineage set as the mean of log(1 + CPM/100) across set members. Scores were standardised across all cells, and each cell was assigned to the set attaining its maximum. A cluster then took the label of the set holding a majority of its cells. Because the rule is comparative, background that elevates all sets equally cancels out. An earlier absolute rule was rendered uninformative by background detection and was discarded before any iron gene was examined (**Supplementary Methods S3**).

### Circularity control

A gene used to define a subset cannot afterwards serve as independent evidence about that subset. The marker panels employed for annotation were therefore audited against the outcome panel. CD163 appears in the mononuclear phagocyte marker panels of GSE136103 and GSE149614 and is at the same time a member of the heme module. Results for CD163 are accordingly reported with that circularity stated at each occurrence, and CD163 never serves as a primary quantity. SLC40A1, HMOX1, FTL, FTH1, TFRC, SLC11A2, and NCOA4 appear in no marker panel in any dataset, as verified directly in the annotation scripts, and are free of this defect. The labelling rule applied to GSE245906 was constructed to exclude every outcome gene, CD163 included, as well as the four markers of the uniform subset rule described below.

### Ambient RNA correction and its domain of validity

None of these series has deposited empty droplets, so soup profiles could not be estimated from them. A SoupX-style correction was implemented directly instead (Young & Behjati, 2020). For each sample, the soup profile was taken as the summed counts across all cells of that sample, normalised to proportions p_g_. The contamination fraction ρ was estimated from a hepatocyte panel (ALB, APOA1, APOA2, APOC3, APOH, HP, FGB, SERPINA1, AHSG, TTR) as the ratio of observed panel signal to the panel signal expected under pure soup. Corrected pseudobulk values were obtained as max(v_g_ - ρUp_g_, 0), with U the pooled UMI total, and the corrected library size as U(1 - ρ).

The estimate was constrained to [0,0.5]. A bound can mask misspecification as well as limit it, so in every cohort the unconstrained estimate was checked against its domain before use (**Supplementary Methods S4**). It lay within the unit interval in all three discovery cohorts. The correction was retained there, and how often the bound was reached is reported as a limitation (R1). In GSE245906 the estimate exceeded unity in every sample, since a CD45-sorted cohort contains essentially no hepatocytes and its soup offers no anchor. Correction was disabled for that cohort on the domain violation alone, without reference to any iron-gene effect. The violation was rare in GSE326201 (3 of 30 pseudobulks), and under the rule fixed in its pre-registration the uncorrected counts became primary. In both replication cohorts the corrected analysis is reported as a sensitivity.

### Iron-handling modules

Modules were fixed in advance and held constant across all analyses. They were export (S_export_ = SLC40A1), storage (S_store_ = FTL, FTH1), uptake (S_uptake_ = TFRC, SLC11A2), heme handling (S_heme_ = CD163, HMOX1) and ferritinophagy (R_ferritinophagy_ = NCOA4). Two composite indices were defined, S_export_ − S_store_ (Iflux_A_, an iron-export polarity index) and S_uptake_ − S_store_ (Hunger). Storage and uptake were deliberately kept apart, given that the iron-responsive element/iron-regulatory protein system drives ferritin and transferrin receptor transcripts in opposite directions (Rouault, 2002). Ceruloplasmin (CP) and STEAP3 were excluded from all modules. Both are predominantly ambient in these data, with 94% and 82% of their signal, respectively, removed by correction in the single-nucleus cohort.

### Pseudobulk construction, scoring, and statistics

All inference used pseudobulk profiles aggregated per donor, or per donor and subset where a decomposition was required. No inference was performed on individual cells. The sampling unit is thus the donor, and pseudoreplication is avoided. Counts were summed within each aggregate, converted to log2 CPM with a prior count of one, and standardised across pseudobulks, and module scores were formed as the mean standardised value of member genes. In every primary test the unit of replication is the donor and never the gene. Module scores are averaged across member genes and only then tested across donors, so co-regulation among members affects the precision of a donor’s score without entering the test as additional replication. The two choices are not interchangeable, and they answer different questions. When one contrast was estimated both ways, the effect size stayed almost unchanged whilst the confidence interval widened roughly tenfold (Z. Wang et al., 2026, **Table S21b**). Aggregates comprising fewer than ten cells were excluded, and a further twenty cells were required across all subsets of a donor and tissue.

With so few donors, exact tests were used throughout in place of asymptotic ones. Paired contrasts were evaluated by exhaustive sign-flip enumeration and unpaired contrasts by exhaustive permutation. The minimum attainable p-value is reported alongside each result so that the limits of resolution are explicit. It is 2/1024 ≈ 0.002 for ten pairs, 2/256 ≈ 0.008 for eight, 2/252 ≈ 0.008 for five against five, and 2/70 ≈ 0.029 for four against four. Ties between the observed statistic and a permuted one were resolved with a relative tolerance. The first version of the analysis code used an absolute tolerance, which fails at expression values of the order of 10^4^ CPM. All analyses using the comparison were re-run after the correction, and one p-value, which is not cited, changed. Confidence intervals were obtained by bootstrap resampling of donors with 2,000 replicates. Multiplicity within each pre-registered family was controlled by the Benjamini–Hochberg procedure (Benjamini & Hochberg, 1995).

That last provision was withdrawn on post hoc review. The withdrawal is recorded here, and not only in the deviation log, because it changes how the tables should be read. Where the family consisted of genes within a single decomposition panel, the procedure does not control the false discovery rate, as the gene-wise composition tests are very nearly perfectly dependent for the reason given in the following section. The corresponding q-values have been removed from the supplementary tables and carry no evidential weight. Families defined across cohorts or across contrasts involve no such dependence and are unaffected.

Per-donor values were plotted and inspected before any cross-cohort concordance was asserted. This rule was adopted after an early claim of replication was found not to hold on inspection of such a plot.

### Decomposition of composition and state

A Kitagawa-style decomposition was applied to separate a change in subset proportions from a change in expression within subsets (Kitagawa, 1955). With π_k_ denoting the UMI share of subset k and e_k_ its CPM value, the difference between conditions A and B decomposes exactly as

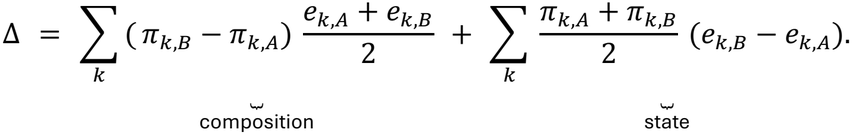

The decomposition was computed per donor, and its components were tested by sign-flip as above. The construction has consequences worth stating. The first concerns collinearity. The composition term multiplies a weight change by an expression level, and the weight change is identical across genes within a donor, so the gene-wise composition components share a common factor by construction. With only two subsets distinguished, each is that donor’s weight change multiplied by the gene’s mean expression gap between subsets. Genes whose gap keeps one sign therefore share the donor-level sign pattern of the weight change, and their sign-flip p-values coincide whenever that pattern is unanimous, as at the minimum attainable value. Their magnitudes differ only through the gaps, so they remain highly correlated but not identical. With more subsets, the correlation depends on how similarly the genes are distributed across subsets. Z. Wang et al. (2026) characterised the resulting rank-one covariance structure for bulk expression. This property belongs to the estimator and is not an artefact of implementation. It explains why the count of significant genes is not reported as a measure of evidence, why gene-wise multiplicity correction was withdrawn, and why the composition test for a subset-enriched gene is not independent of a test of that subset’s abundance. The second property is that the ratio of composition to total difference becomes ill-conditioned whenever the total approaches zero. Such ratios are reported only where the total is bounded away from zero.

### Subset definition and its sensitivity

How much of a difference is attributed to composition depends on how the resident subset is delimited. Two definitions were therefore carried in parallel throughout. Definition K assigns labels at cluster granularity, from whole-transcriptome clustering in the primary cohorts and, in GSE245906, from a majority vote of the marker rule within each depositor-defined cluster. Definition U applies a uniform per-cell rule, detection of at least two of CD5L, MARCO, TIMD4, and VSIG4, identically across all cohorts. In the primary cohorts the two definitions differ in construction as well as granularity, because Definition K rests on a comparative lineage score and not on the marker rule. Whether the contrast between them nonetheless reduces to granularity under a common marker set was tested and not assumed. Each cluster of GSE149614 was labelled by majority vote of the marker rule, and the result was compared with the annotation (see below). The threshold is not equivalent across assay chemistries, since detection rates differ between single-cell and single-nucleus data. Cross-cohort comparisons of subset fraction are accordingly treated as qualitative.

### Post hoc examination of the labelling rule and of share uncertainty

Two analyses were added after the manuscript had been drafted. They responded to two observations, namely that Definition U carries free parameters (its marker panel and threshold) that had not been varied, and that composition shares had been reported without intervals. Both analyses are post hoc and are identified as such wherever they are cited. Each was specified in a dated document, recording what had already been seen, before it was run (**Supplementary Methods S5**).

The first analysis applied a family of labelling rules to the same GSE149614 macrophages, pseudobulks, ambient correction and decomposition as Definition U, so that only the rule differed. The family comprised fourteen per-cell rules varying the marker panel and threshold, a cluster-level majority vote of Definition U, and a hybrid that labelled as resident only those cells meeting Definition U within clusters labelled resident under Definition K. Decision rules for SLC40A1 were fixed in advance. The second analysis attached donor-bootstrap intervals (5,000 replicates, percentile) to the composition shares of SLC40A1, FTL, HMOX1 and CD163 under both definitions, in every cohort with a decomposition. The same resampled donors were used for both definitions, giving their difference a paired interval. The reporting rule for ratios was applied unchanged.

Percentile intervals for a ratio of means can under-cover when donors are few, so their calibration was checked afterwards by simulation (**Supplementary Methods S6**). At eight donors and the signal-to-noise ratio of the GSE149614 ferroportin difference, simulated coverage was 93.0% for a share and 91.6% for a paired difference between rules, against a nominal 95%. It reached 94% only at twelve donors. Fieller intervals for a ratio of means (Fieller, 1954) were therefore added for the paired differences. Each used, per donor, the mean of the total differences under the two rules, which for SLC40A1 differ by at most 145 CPM against a mean of about 1,050. In simulation the Fieller interval over-covered (about 97%) and was unbounded in a quarter to a third of cohorts. It therefore serves as a conservative check and does not replace the bootstrap. The same simulation showed that the exact sign-flip test stayed close to its level when donor values were symmetric (rejection 3.5–5.8% at α = 0.05) but reached 8.2% when they were resampled from the skewed observed residuals. The simulation and the Fieller intervals are post hoc.

A closed form for the composition component under a per-cell rule of given sensitivity and false-positive rate was derived and checked numerically against explicit mixtures and against simulated cells. Its prediction was then compared with the observed SLC40A1 share for the fifteen rules of the family other than the cluster rule, which served as reference. The comparison was specified in a dated document, with its decision criteria, before it was run, and it is post hoc to the rule family (**Supplementary Methods S7**).

The trade-off between phenotype leakage and inversion was tested on semi-synthetic cohorts drawn from the GSE149614 macrophages of the eight paired donors. Each cohort was reclustered with the pipeline used for the discovery data, at five levels of Harmony integration and four resolutions, and labelled by the cluster-majority form of Definition U. Its composition share was compared with that under the original annotation. The design, predictions and decision rules were fixed in a dated document before the simulation was written (**Supplementary Methods S8**).

### Confirmatory replication

The GSE245906 analysis was specified in full before the expression matrix was retrieved. Definition U was nominated as primary because it had yielded the more conservative estimate in GSE149614. Five falsifiable hypotheses were registered with their decision rules. These held that (1) the composition component for SLC40A1 differs from zero and is negative, (2) it accounts for more than half the total difference, (3) the resident-like fraction is lower in tumour in at least eight of ten donors, (4) the state component for HMOX1 differs from zero, and (5) the composition component for HMOX1 accounts for more than three-tenths of the total. The pre-registration also stipulated the interpretation to be adopted should the first hypothesis fail, and that stipulation was followed.

A second confirmatory cohort, GSE326201, was registered after the first replication failed. The reasoning was that the first failure arose from the absence of the subset under test, and not from the account being wrong. That reasoning is itself testable. The registration therefore specified a feasibility gate, to be evaluated before any hypothesis was examined and reported whether or not it passed. The gate required a median per-donor marker-rule fraction of at least 0.30 among non-tumour macrophages, with CD5L detected in at least 5% and TIMD4 in at least 2% of those cells. Had the gate failed, the cohort would have been reported as unsuitable and the hypotheses left untested, as in the first replication. The same five hypotheses were registered, with thresholds adjusted for eight pairs in place of ten. The handling of ambient correction was specified conditionally on how the estimator behaved within its domain, and a reporting rule for ratios was added in response to the ill-conditioned ratio met in the first replication. Two analyses reported for this cohort were not registered and are identified as post hoc throughout. One is the depth-matched thinning control, specified in its own dated document before being run but after per-donor depths had been inspected. The other is the derivation and evaluation of the condition under which a cluster-level label inverts.

### Software and availability

Analyses were performed in R 4.6.1 using Seurat 6.0.1, SeuratObject 5.4.0, harmony 2.0.5, Matrix, and data.table. The largest matrices were streamed through awk to stay within the available memory. All analysis scripts, pre-registration documents, deviation logs, and result tables are distributed with the manuscript.

## Results

### R1. Ambient hepatocyte RNA and specimen type are large confounders in single-cell liver data

Hepatocyte transcripts pervade the macrophage compartment of the discovery cohorts. Albumin (ALB) was detected in 68–100% of cells annotated as macrophages in the HCC cohort and in 85% of macrophage nuclei in the single-nucleus cohort. Proportions of this size cannot plausibly reflect endogenous transcription in a mononuclear phagocyte. They index ambient RNA released during tissue handling instead. The correction this required was correspondingly large. The estimated contamination fraction reached the imposed bound of 0.5 in 28 of 59 samples in GSE202379 (median 0.468), in 10 of 29 pseudobulks in GSE136103 (median 0.361), and in 4 of 18 macrophage pseudobulks in GSE149614 (median 0.227). On these samples the true fraction probably exceeds the bound, and some contamination therefore persists after correction (**Figure 1d**, which pools all pseudobulk units per cohort and so gives slightly different denominators). In GSE326201 the unconstrained estimate exceeded unity in three of thirty units, which places it outside the domain of the correction altogether. The cohorts, the modules and the analysis flow are set out in **Figure 1a–1c**.

**Figure 1.**
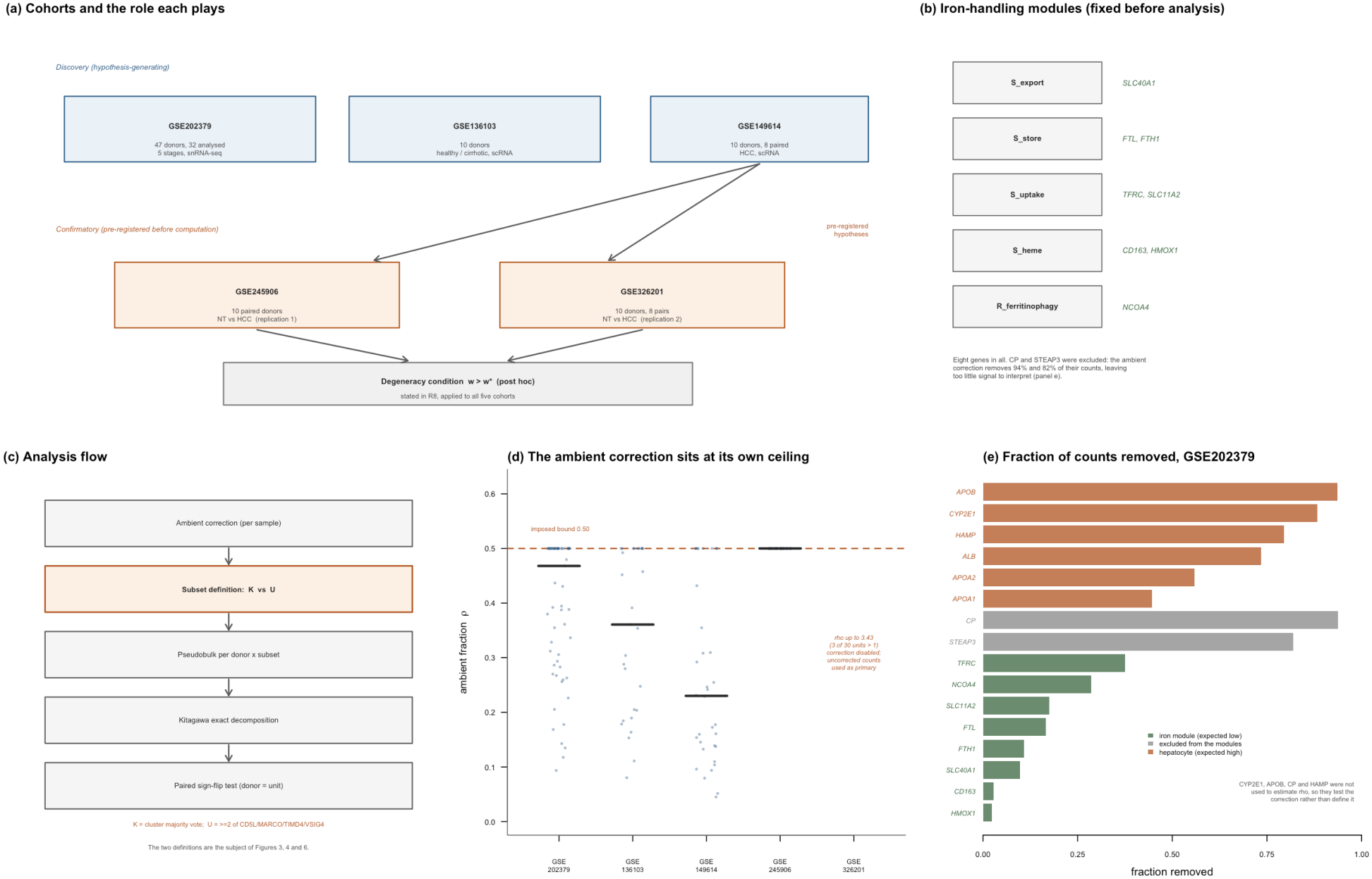
Study design, iron-handling modules, analysis flow, and the limits of the ambient correction. (a) The cohorts and their roles: three discovery cohorts (GSE202379, 32 of 47 donors with at least twenty macrophages, single-nucleus; GSE136103, ten donors; GSE149614, eight paired donors) and two confirmatory cohorts registered before computation (GSE245906, ten paired donors; GSE326201, eight pairs). The degeneracy condition of R8 is post hoc. (b) The five iron-handling modules, fixed before analysis (eight genes). CP and STEAP3 were excluded because the ambient correction removes 94% and 82% of their counts (e). (c) Analysis flow. The highlighted step is the choice of subset definition: K assigns a cluster by majority vote, whereas U requires detection of at least two of CD5L, MARCO, TIMD4 and VSIG4 per cell. (d) Ambient fraction ρ per pseudobulk unit, with medians. The bound of 0.50 binds in 28 of 59 units in GSE202379, 10 of 29 in GSE136103, all 40 in GSE245906 and 7 of 34 in GSE149614. In GSE326201 the unconstrained estimate exceeds unity in 3 of 30 units. Uncorrected counts were therefore primary there, as pre-registered. (e) Fraction of counts removed by the correction in GSE202379, by gene. Hepatocyte genes not used to estimate ρ (CYP2E1, APOB, CP, HAMP; 80–94% removed) test the correction. CD163 and HMOX1 lose under 3%.

The consequences fall unevenly across the iron panel, and they do so systematically. On correction in the single-nucleus data, ceruloplasmin (CP) and STEAP3 lost 94% and 82% of their apparent macrophage signal, respectively, and both were excluded from all modules (**Figure 1e**). Among the retained genes, SLC40A1 is the most vulnerable to ambient signal, because hepatocytes express it at moderate levels (detection fraction 0.29). HMOX1 (0.05) and CD163 (0.15), by contrast, are barely expressed by hepatocytes and are consequently robust to this particular artefact. Contamination is also unbalanced across the HCC contrast. The estimated fraction was lower in tumour than in adjacent liver in six of eight donors of GSE149614, falling in one donor from 0.50 to 0.08. Its direction alone does not settle whether residual contamination could produce the principal findings, and the question was bounded empirically instead. Abandoning the correction altogether leaves all contamination in place, not just the part beyond the bound. Doing so changed the size of the total differences (SLC40A1 −793 against −1,055 CPM corrected), yet the composition component stayed significant for SLC40A1, FTL, CD163 and HMOX1 (p = 0.0078 for each), and the SLC40A1 composition share stayed at 1.00 against 0.98 (R5; **Supplementary Figure S2**). This is expected under the soup model. Contamination adds approximately the same CPM to every subset of a sample, and a shift common to all subsets cancels from the composition term, whose weight changes sum to zero, so the state term absorbs it.

Specimen type is a second confounder. In GSE202379 it cannot be separated from disease stage at all, since intermediate stages are represented by needle biopsies and the extremes by multi-lobe tissue. R2 shows what this means in practice.

### R2. Macrophage iron programmes do not shift convincingly across the MASLD to MASH spectrum

None of the seven pre-registered tests in GSE202379 survived false discovery rate control across 32 evaluable donors (module scores in **Supplementary Table S5**). None of eleven sensitivity analyses produced an association that would have survived either (**Supplementary Figure S3**). The strongest association, between disease stage and the uptake module, was carried almost entirely by TFRC (Spearman ρ = 0.43, p = 0.016, q = 0.11) and proved to be an artefact of specimen type. Among needle biopsies alone, which hold tissue source constant across stages 1 to 3, it fell to ρ = 0.06 (p = 0.78; **Figure 2a**, **2b**). The contamination estimates explain why. They sit at the imposed bound in every biopsy stratum and well below it in the multi-lobe specimens of stages 0 and 4 (**Figure 2d**; **Supplementary Tables S2** and **S3**). Neither a progressive shift toward iron storage nor its converse was supported, and the iron-export polarity index exhibited no stage-wise trend. Within the biopsy stratum one post hoc signal emerged, a decline of the heme-handling module from MASLD to MASH with cirrhosis (ρ = −0.55, p = 0.005; **Figure 2c**). TREM2 was not detected in this cohort. Lipid- and scar-associated macrophage states therefore cannot be resolved in these nuclei.

**Figure 2.**
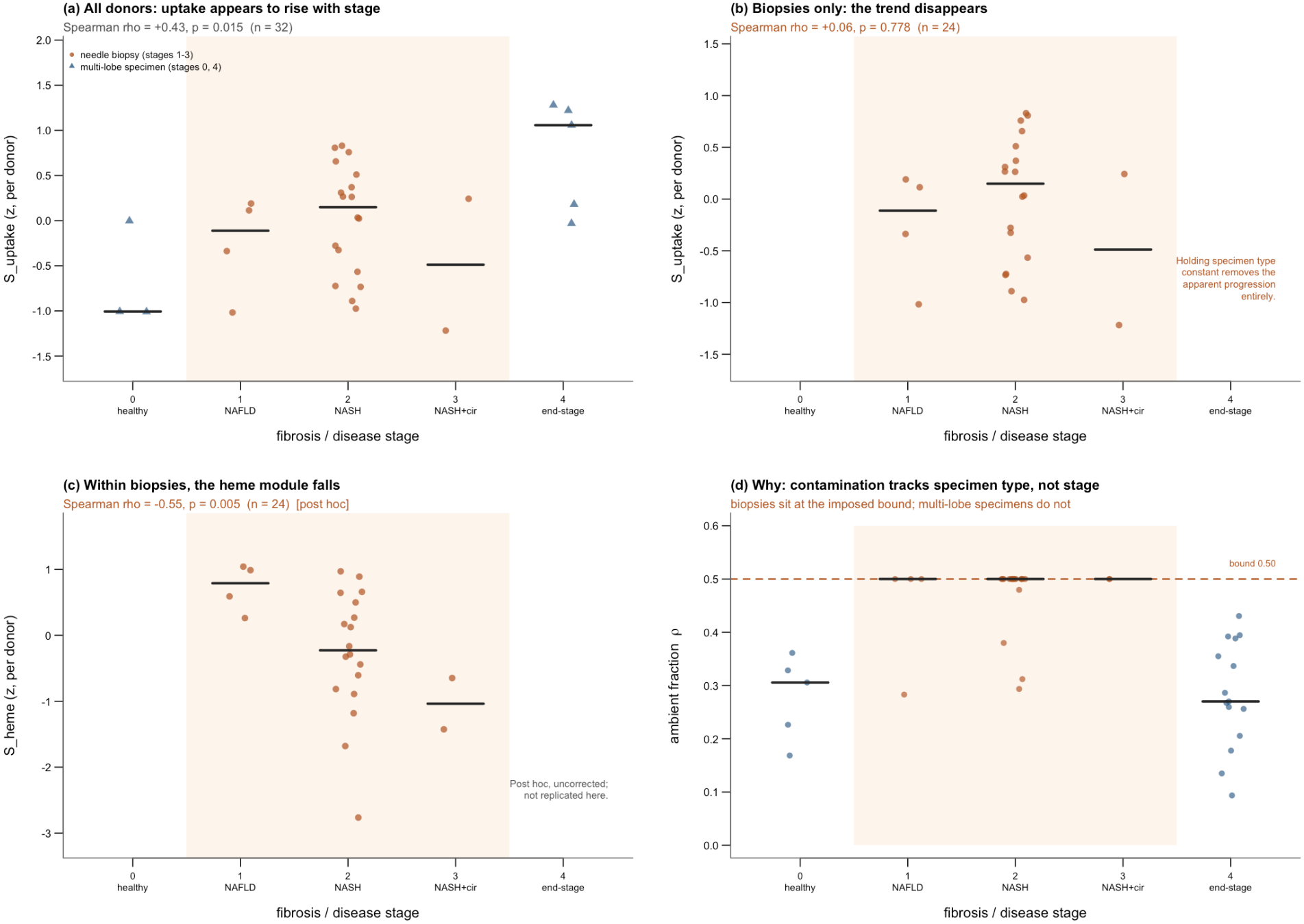
The apparent uptake trend across the MASLD to MASH spectrum is an artefact of specimen type (GSE202379). (a) Per-donor S_uptake_ against stage for 32 donors. Symbols mark specimen type, and the shaded band stages 1–3 (needle biopsies; stages 0 and 4 are multi-lobe specimens, inferred from lobe pattern and identifiers). Spearman ρ = +0.43 (p = 0.015, asymptotic; 0.016 by the registered permutation test, R2). (b) The same score in the 24 biopsy donors, holding specimen type constant: ρ = +0.06 (p = 0.78). (c) S_heme_ against stage in the biopsy donors (ρ = −0.55, p = 0.005). This signal is post hoc, uncorrected and unreplicated. (d) Ambient fraction ρ by stage: biopsies sit at the bound at every stage and multi-lobe specimens well below it, so residual contamination tracks specimen type.

### R3. In cirrhosis, the Kupffer-cell heme programme declines within cells

In GSE136103, 780 Kupffer cells, 2,952 tissue monocytes and 428 scar-associated macrophages were annotated in-house (**Figure 3**; marker detection per cluster in **Supplementary Figure S1**). Within the Kupffer compartment, the heme module was 1.36 standardised units lower in cirrhotic than in healthy donors (p = 0.029, the minimum attainable with four donors against four). Every cirrhotic donor lay below every healthy one. CD163 is both a member of this module and an annotation marker, so the contrast was repeated with each member alone. HMOX1 gave −1.32 (p = 0.06) and CD163 −1.39 (p = 0.09), which means the decline does not rest on the labelling gene. The storage module did not rise (−0.86, p = 0.26). NCOA4 fell across the total mononuclear phagocyte compartment (−1.47, p = 0.016), but it did not replicate in the single-nucleus cohort and is treated as a hypothesis (Discussion).

**Figure 3.**
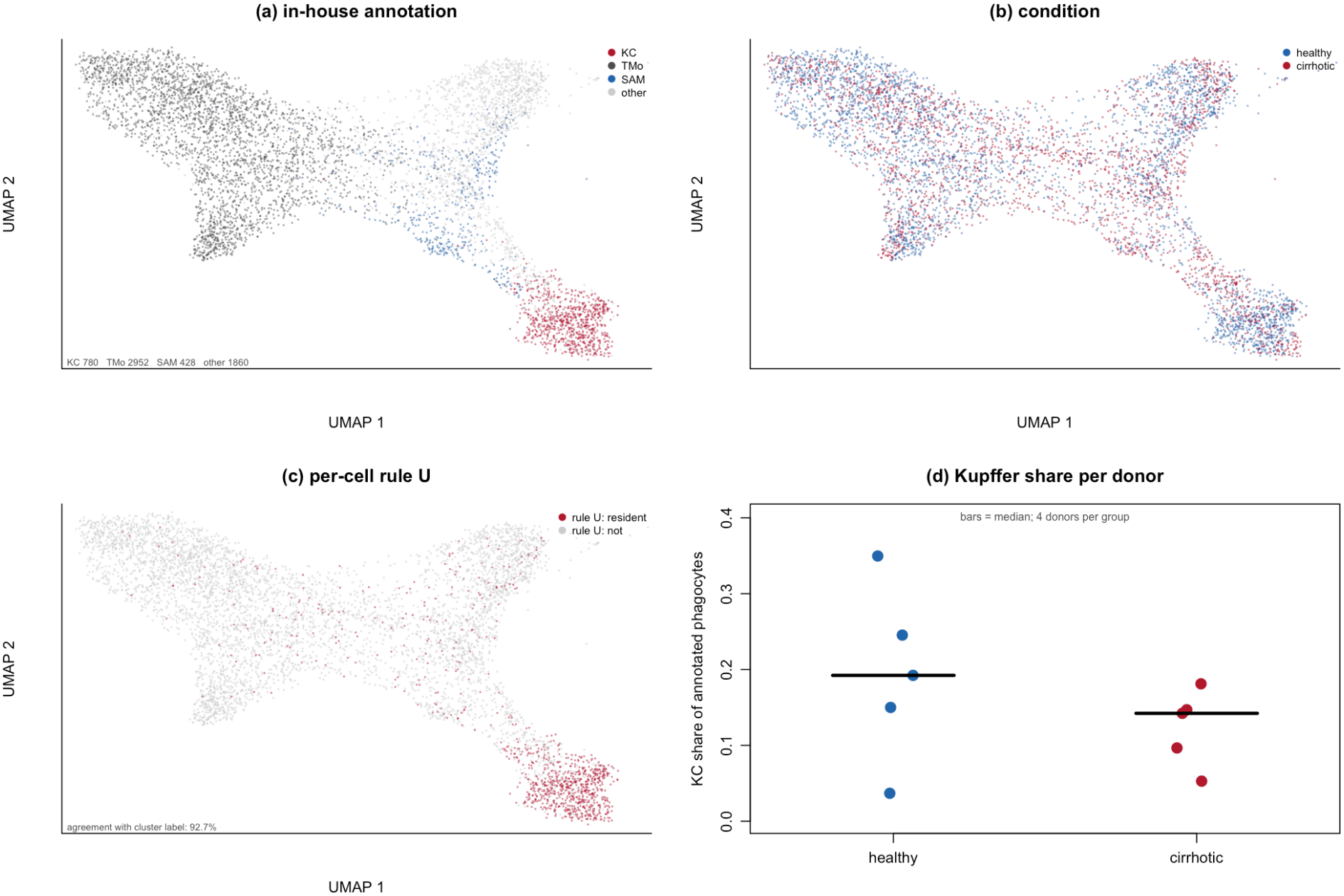
Annotation and subset structure of the cirrhosis cohort (GSE136103). (a) UMAP of 6,020 mononuclear phagocytes by in-house annotation: Kupffer cells (cluster 2, n = 780), tissue monocytes (clusters 0, 1, 5, 9; n = 2,952) and scar-associated macrophages (clusters 7, 10; n = 428). The 1,860 unassigned cells are excluded. (b) The same embedding by condition. Healthy and cirrhotic cells intermix, including within the Kupffer lobe, so the condition for label inversion (R8) is not met. (c) The same embedding by Definition U, which marks 648 of the 780 cluster-defined Kupffer cells and 306 cells outside it (agreement 92.7%). (d) Kupffer-cell share of the three subsets per donor (medians 0.19 healthy, 0.14 cirrhotic; four donors per group, minimum attainable p = 0.029). Shown for dispersion. No composition component reached significance.

The decomposition is reported in full here, and not only in its most favourable form. Across the whole compartment, the intervals for the total difference in SLC40A1, CD163 and HMOX1 all include zero, which makes their shares uninterpretable under the pre-registered rule. The only significant component is the state term for CD163 (p = 0.032), and CD163 is the circular gene. A split of roughly half composition and half state appears only in the sensitivity analysis that excludes monocytes (composition 49–73%; composition p = 0.024). The evidence for this section therefore comes from the direct within-Kupffer-cell test and not from the decomposition.

### R4. In HCC, hepatocyte HAMP collapses whilst macrophage iron differences track composition

Hepcidin (HAMP) transcription in malignant hepatocytes fell by 11.9 log2 CPM relative to paired adjacent liver in all eight donors (p = 0.0078, the minimum attainable with eight pairs). This replicates the collapse reported from single-cell data (Hu & Wu, 2021).

Three of nineteen myeloid clusters (3,036 cells) were annotated Kupffer-like on MARCO and CD5L expression (Figure 4a). Within macrophages, tumour exhibited lower heme (−1.63, p = 0.0078, q = 0.055) and export (−1.16, p = 0.023, q = 0.082) modules. The iron-export polarity index, however, did not rise (−0.70, p = 0.35), so the pre-registered iron-donor phenotype of tumour-associated macrophages finds no support here. The resident-like fraction differs sharply between tissues. Under the cluster definition it falls from 0.52–0.94 in adjacent liver to approximately zero in tumour, and under the uniform rule from a median of 0.86 to 0.16 (**Figure 4c**, **4d**). Each fraction quoted here names the definition that produced it.

**Figure 4.**
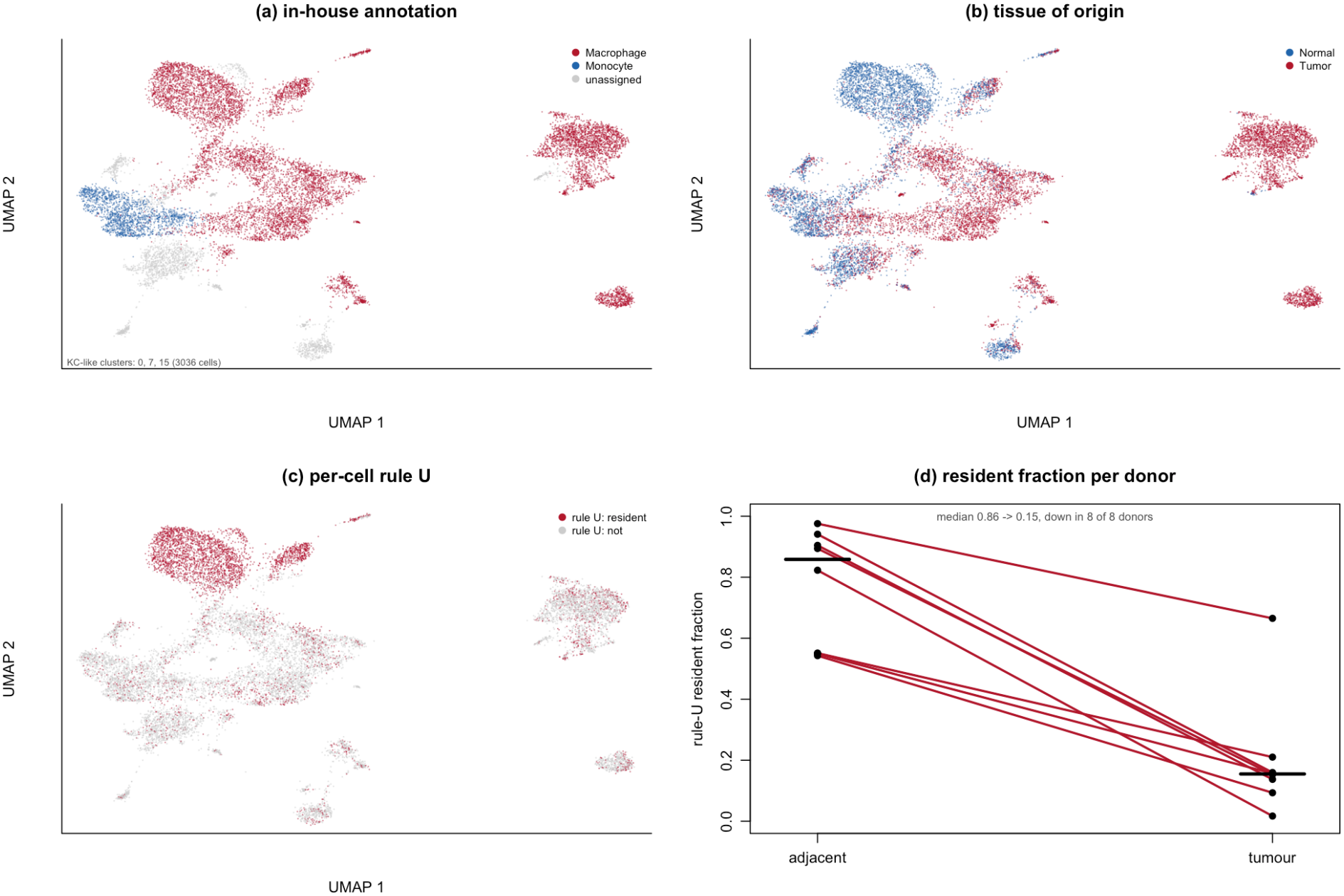
Annotation and subset structure of the HCC cohort (GSE149614). (a) UMAP of 13,784 myeloid cells (Harmony embedding) by in-house annotation. Clusters 0, 7 and 15 (n = 3,036) are Kupffer-like on MARCO and CD5L, and 2,246 cells in seven clusters are unassigned. (b) The same embedding by tissue. Adjacent-liver and tumour cells are largely segregated (adjusted mutual information 0.1313; Figure 6d, 6e), which is why the cluster label survives in this cohort. (c) The same embedding by Definition U. Resident-like cells concentrate in the adjacent-liver region. (d) Definition-U resident fraction per paired donor. It declines in eight of eight, median 0.86 to 0.15 (p = 0.0078, the minimum attainable), reproducing R4 by an independent code path.

Excluding resident-like clusters abolished both macrophage differences (heme −0.17, p = 0.45; export +0.53, p = 0.38, seven pairs). The apparent reprogramming is thus carried by the presence or absence of a subset. Under the cluster definition, composition accounted for 0.98 of the SLC40A1 difference (95% donor-bootstrap interval 0.76–1.87; component p = 0.0078; state p = 0.91). It also accounted for 1.05 of FTL (0.59–2.52), 0.81 of HMOX1 (0.63–0.99) and 0.72 of CD163 (0.55–0.90), and the component was negative in eight of eight donors for SLC40A1, CD163 and HMOX1. Because a share is a ratio to a total that varies across donors, its interval is asymmetric. It may exceed unity without implying that composition exceeds the difference.

These shares depend on how the resident subset is delimited. The uniform rule labelled 1,236 macrophages as resident-like that the cluster rule had not, and withdrew the label from 282. The shares then fell to 0.55 (0.34–1.41) for SLC40A1, 0.52 (0.20–1.07) for FTL, 0.36 (0.27–0.46) for HMOX1 and 0.36 (0.29–0.42) for CD163. By the bootstrap, the paired difference between the definitions excluded zero for every gene, at 0.43 (0.14–0.79), 0.52 (0.07–1.99), 0.46 (0.26–0.63) and 0.35 (0.16–0.58), respectively (**Supplementary Table S10**). For the two genes with the noisiest totals, that conclusion depends on the interval method. Fieller intervals for the same differences, added post hoc (Methods), excluded zero for HMOX1 (0.16–0.69) and CD163 (0.07–0.71) but not for SLC40A1 (−0.21 to 0.97) or FTL (−0.07 to 2.66). The gap between the cluster and uniform definitions is therefore not established for ferroportin itself, and R5 shows where the dependence on the rule lies. Under both definitions the composition component remained significant (exact p 0.0078–0.039). Its magnitude changed, whilst its existence and sign did not. The state component behaved differently for the two heme genes. For CD163 it was significant under every rule examined in R5 (p = 0.0078–0.023). For HMOX1 it was significant under the uniform and residency-specific per-cell rules (p = 0.0078–0.016) and not under the cluster rule (p = 0.13). An intrinsic reduction of the heme programme therefore accompanies the loss of resident cells. Its HMOX1 magnitude under the uniform rule (−400 CPM) is, nonetheless, two to three times that under residency-specific rules (−145 to −196 CPM), for the reason R5 identifies.

Across donors, the two hepcidin-axis observations are not coupled. The per-donor changes in hepatocyte HAMP and macrophage SLC40A1 correlate at ρ = −0.26.

### R5. The composition share is a property of the labelling rule, and tracks marker specificity

GSE149614 is the only cohort that supports an interpretable comparison across definitions. In GSE136103 the interval for the total difference included zero for all four genes, so its shares (0.26 to 1.07, with intervals 1.6 to 8.4 units wide) are not interpreted (**Supplementary Table S10**). Under the uniform rule they lie between 0.40 and 0.50 for SLC40A1, CD163 and HMOX1, with p = 0.21 for every gene. That coincidence reflects the weight change that all genes share within a donor (Methods), the rank-one structure characterised by Z. Wang et al. (2026) and taken up in R7. In GSE149614 the sampling uncertainty of the SLC40A1 and FTL shares is as large as the gap between definitions (interval widths 1.07–1.93 against paired differences 0.43–0.52). Only for HMOX1 and CD163 are shares estimated more precisely than that gap (**Figure 5a**, **5b**; **Supplementary Table S7**). The instability is specific to the labelling rule. Within a cohort, the pre-specified sensitivity analyses move shares by less than about 0.2 (**Supplementary Figure S2**), and the SLC40A1 share without ambient correction is 1.00 against 0.98.

**Figure 5.**
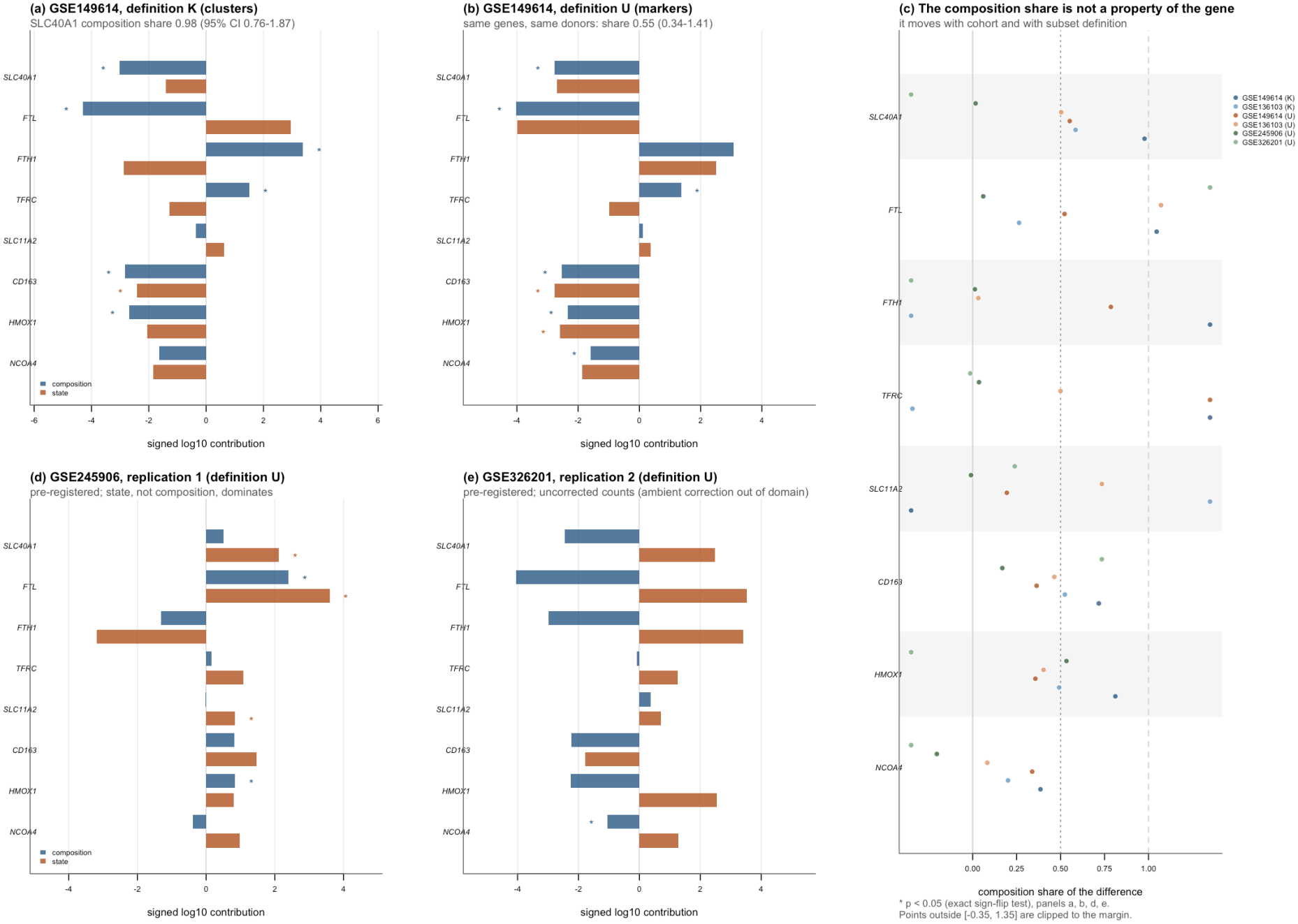
The composition share is a property of the analysis, not of the gene. (a) Kitagawa decomposition of the normal-to-tumour difference in GSE149614 under Definition K. Composition and state components sum to the observed difference. Bars use a signed log modulus, sign(x)·log10(1+|x|), and asterisks mark p < 0.05 (exact paired sign-flip, eight donors). SLC40A1 composition share 0.98 (95% donor-bootstrap interval 0.76–1.87; Supplementary Table S10). (b) The same genes, donors and test under Definition U: SLC40A1 share 0.55 (0.34–1.41), paired difference from (a) 0.43 (bootstrap interval 0.14–0.79; post hoc Fieller interval −0.21 to 0.97, which includes zero). Only the labelling rule differs, and Figure 6a traces the difference to VSIG4. (c) Composition share (composition component divided by observed difference) for every gene in all six analyses. Values outside [−0.35, 1.35] are clipped. Such values arise where the difference is near zero and the ratio is ill-conditioned, and under the reporting rule (Methods) they are not interpreted as shares. (d) First pre-registered replication, GSE245906, Definition U: state dominates for most genes, and the composition account was not confirmed. (e) Second pre-registered replication, GSE326201, Definition U, uncorrected counts (Figure 1d): the composition account was again not confirmed.

The uniform rule has two free parameters, its four-marker panel and its threshold of two. A family of fourteen per-cell rules varying them was examined post hoc, together with a hybrid applying the uniform rule within the cluster-defined resident subset (Methods; **Supplementary Table S9**). The SLC40A1 share ranged from 0.17 to 1.02 (**Figure 6a**). This range is roughly twice the gap between the cluster and uniform definitions, and the share was not monotone in the threshold (0.17, 0.55, 0.80 and 0.45 at one to four markers). The pre-specified stability criterion required each leave-one-out panel to fall within 0.15 of the uniform share. It failed, with shares of 0.28 without CD5L, 0.77 without MARCO, 0.55 without TIMD4 and 1.02 without VSIG4.

**Figure 6.**
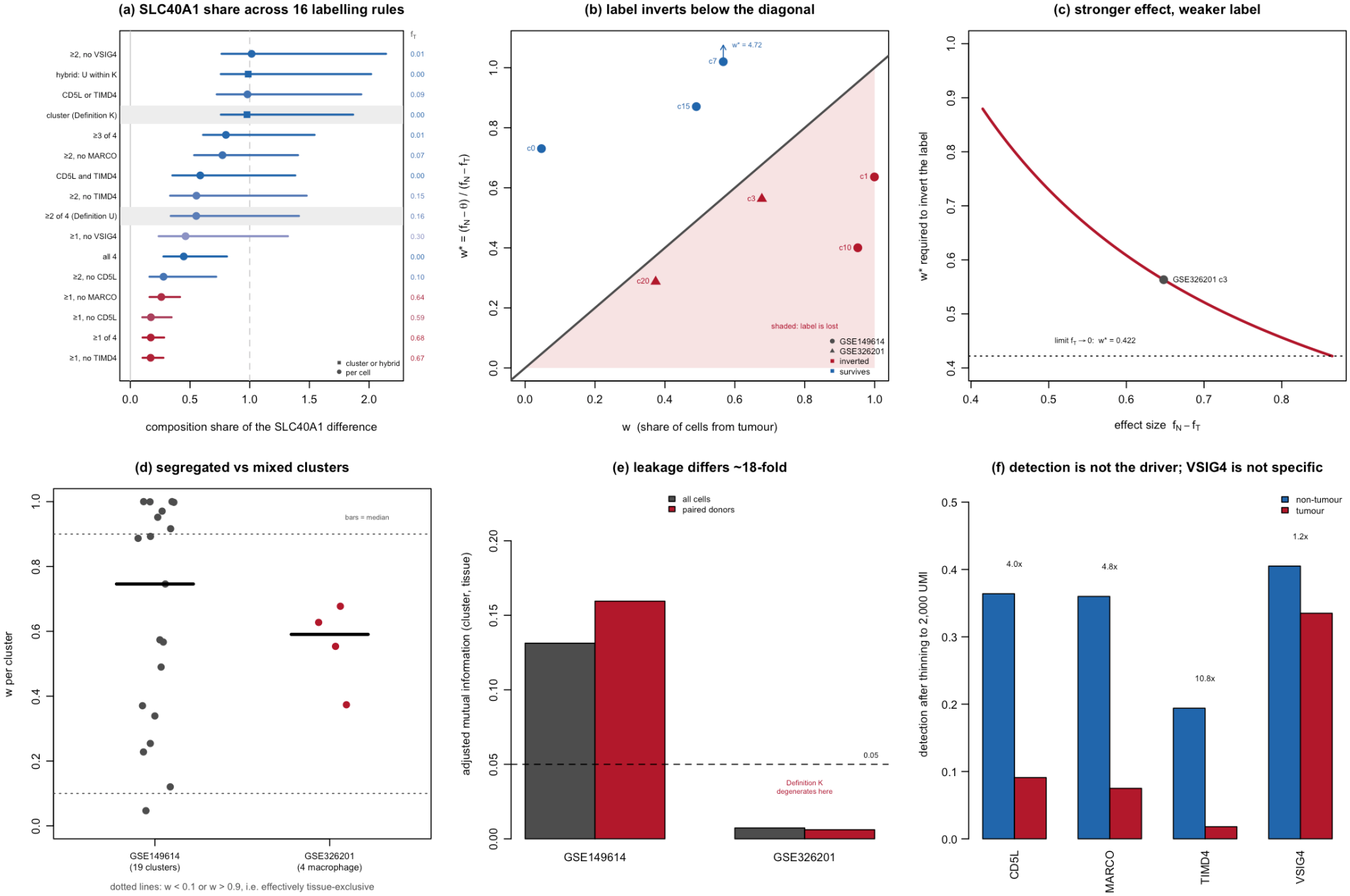
The labelling rule determines the composition estimate: per-cell rules through the specificity of their markers, cluster labels through inversion. (a) SLC40A1 composition share in GSE149614 under sixteen labelling rules (post hoc): Definition K, a hybrid applying Definition U within Definition K clusters, and fourteen per-cell rules varying panel and threshold. Points are shares, bars 95% donor-bootstrap intervals (5,000 replicates). Intervals can exceed 1 because the denominator varies. Definitions K and U are shaded, and colour and the right-hand column give the median resident-like fraction in tumour (f_T_). Shares range from 0.17 to 1.02 and fall as f_T_ rises (Spearman ρ = −0.73), and rules confined to CD5L or TIMD4 agree with Definition K. The cluster-level majority vote of Definition U selects the same clusters as Definition K and is not shown. (b) Each candidate cluster (f_N_ ≥ θ = 0.50) by tumour-cell share w against the inversion threshold w* = (f_N_ − θ)/(f_N_ − f_T_). Four of seven lie in the shaded region w > w* and lose the label. Cluster 7 of GSE149614 has f_T_ > θ (w* = 4.72) and cannot invert. (c) w* against effect size f_N_ − f_T_ at f_N_ = 0.865: the larger the loss in tumour, the smaller the tumour share that inverts the label (limit 0.422). Marked: cluster 3 of GSE326201. (d) Tumour-cell share w per cluster: GSE149614 clusters are segregated (seven of nineteen above 0.9), GSE326201 macrophage clusters mixed (0.37–0.68). Bars mark medians, and w for two GSE326201 clusters was back-derived (±0.01). (e) Adjusted mutual information between cluster and tissue, over all cells and paired donors, with the dashed line at 0.05. The low-leakage cohort, GSE326201, is the one in which Definition K degenerates. (f) Marker detection in GSE326201 macrophages after thinning every cell to 2,000 UMI. CD5L, MARCO and TIMD4 remain 4.0- to 10.8-fold higher in non-tumour tissue, whereas VSIG4 is near parity (1.2-fold), and its omission raises the share in (a) from 0.55 to 1.02.

The variation has an identifiable source. Removing VSIG4 raised the share from 0.55 to 1.02 (paired difference 0.46, bootstrap interval 0.30–0.83, Fieller interval 0.18–1.19) by lowering the median resident-like fraction in tumour from 0.158 to 0.015. VSIG4 is detected on tumour-associated macrophages, so it admitted them to the resident subset and shrank the apparent loss. The same mechanism produces the lowest shares, at a threshold of one marker (0.17–0.26), under which more than half of tumour macrophages qualified. The opposite mechanism yields the intermediate shares of the strictest rules. These labelled only 33–39% of adjacent-liver macrophages, against 82% under the cluster rule (all four markers, 0.45; both CD5L and TIMD4, 0.59). Rules that were both sensitive in adjacent liver and specific in tumour converged on 0.77–1.02 irrespective of granularity. Requiring either CD5L or TIMD4 gave 0.98, identical to the cluster rule (paired difference −0.21 to 0.23), and the hybrid gave 0.99. Across all sixteen rules, the share correlated with the tumour resident-like fraction at Spearman ρ = −0.73. Granularity mattered only through specificity. A majority vote of the uniform rule selected exactly the annotated resident clusters (0, 7 and 15, at 0.95, 0.81 and 0.62, against at most 0.25 elsewhere), thereby absorbing the scattered false positives that the per-cell rule admits. VSIG4 is also the one marker whose detection reached parity between tissues at equal depth in another cohort (R7; **Supplementary Figure S5**).

No single summary figure is therefore defensible. The composition share is reported as a range across labelling rules, each with its interval. A per-cell rule removes the inversion failure that R8 derives for cluster labels. It transfers the dependence, however, to the specificity of its markers, and on these data the transferred dependence is comparable in size to the one removed.

The aetiological contrast could not be assessed. With five donors against three, the single nominal signal was a higher uptake module in hepatitis B-associated tumours (+1.31, p = 0.036, q = 0.19), and it rested on one donor. It is exploratory only.

### R6. A pre-registered replication failed, and the failure localizes the effect to the dissociation protocol

The composition account was put to confirmatory test in GSE245906, a CD45-sorted cohort of ten paired HCC and adjacent-liver samples. Five hypotheses were registered with their decision rules before the expression matrix was retrieved. All five failed (**Figure 5d**). The composition component for SLC40A1 was positive, not negative, and did not differ from zero (+2.25 CPM, p = 0.127). Its share was 0.017 against the registered threshold of 0.50. The resident-like fraction was higher in tumour (+0.040, rising in seven of ten donors), and the state component for HMOX1 did not differ from zero (p = 0.967). The fifth hypothesis, concerning the composition share of HMOX1, met its threshold at 0.533. It was withdrawn on post hoc review, as described below.

This cohort cannot test the account, because resident Kupffer cells are effectively absent from it. CD5L was detected in 0.8% of macrophages and TIMD4 in 0.3%, at a median depth of 10,202 UMI per macrophage, and only 22 of 96,229 cells expressed both. Nor does any cluster hide them. The highest rule-U fraction in any of the twenty-two clusters is 0.157, against the 0.50 that Definition K requires (**Supplementary Figure S4**; **Supplementary Table S4**). The surviving markers, MARCO and VSIG4, are shared with tumour-associated macrophages. VSIG4 rose in tumour (0.288 against 0.142), which accounts for the reversed direction of the resident-fraction test. A loss cannot be measured in a population already absent from the reference tissue. The hypothesis is therefore untested, not refuted.

The failure of the first two hypotheses holds up under scrutiny. Two donors with fewer than ten non-tumour resident-like cells had their weights set to zero and their state terms imputed, which biases the analysis in favour of composition. Excluding them left the share at 0.016. The fifth hypothesis did not survive the same check. Its pass reflected an ill-conditioned ratio, as the HMOX1 total was +11.2 CPM whilst state components ranged from −460 to +160 across donors, and excluding the imputed donors reversed the total to −2.06. What survives is a small but consistently positive HMOX1 composition component (+6.00 CPM, nine of ten donors, p = 0.0059; +6.50, p = 0.023, without the imputed donors).

The cohort also yields positive findings of its own. State components were significant for SLC40A1 (131 of 133 CPM, p = 0.0078, opposite in direction to GSE149614), FTL (3,930 of 4,180, p = 0.0020) and SLC11A2 (p = 0.0020). Among non-resident macrophages, the ferritin light-to-heavy ratio shifted (FTL 10,975 to 14,682 CPM; FTH1 17,662 to 13,155).

The composition share therefore depends jointly on biology, tissue handling and labelling rule. In the cohort that preserves resident cells it was 0.17 to 1.02 across rules, and 0.98 (0.76–1.87) under the cluster rule. Where those cells are nearly undetectable it was 0.017 (−0.001 to 0.14), with the difference reversed in sign. Attributing their absence to CD45 sorting and warm dissociation is an inference, which the Discussion examines. Any quantitative claim about composition must be conditioned on evidence that the subset is present, assessed with residency-specific markers such as CD5L and TIMD4.

### R7. A second pre-registered replication, in a cohort that passes the feasibility gate, again failed to confirm the composition account

Suppose the first replication failed because the protocol removed the subset. A cohort in which resident cells survive should then permit the test. GSE326201 (ten donors, eight complete pairs) was registered as a second confirmatory cohort, with hypotheses, decision rules and a feasibility gate fixed before its files were retrieved. Quality control retained 89,489 of 96,447 cells. Of 26 clusters, four (15,843 cells) were labelled macrophage and two (4,510 cells) hepatocyte, confirming an unsorted preparation.

The gate passed decisively. CD5L was detected in 38.2% and TIMD4 in 27.2% of non-tumour macrophages, against 1.3% and 0.6% in the sorted cohort, at about 63% of that cohort’s depth (median 6,420 against 10,202 UMI). The per-donor median marker-rule fraction was 0.361, against a threshold of 0.30. The ambient estimator violated its domain in 3 of 30 pseudobulks (against 20 of 20 in the sorted cohort), consistent with hepatocytes providing a soup anchor. Uncorrected counts were primary under the registered rule, and correction changed no verdict.

None of the five registered hypotheses was confirmed (**Figure 5e**; all ten registered hypotheses across both replications are listed in **Supplementary Table S6**). The SLC40A1 composition component was negative as predicted, at −286 CPM with a bootstrap interval excluding zero (−485 to −95). The paired sign-flip test, however, gave p = 0.0625, the smallest attainable with eight pairs when five move in the predicted direction, so H1 failed on its registered threshold. H3, the decline in resident fraction, failed at five of eight donors against a requirement of seven. H4 failed outright (HMOX1 state +340, p = 0.383). H2 and H5 could not be assessed, because the interval for the total difference included zero. For SLC40A1 the total was approximately nil (+19 CPM, −415 to +422), combining a detected composition component with an undetected state component of opposite sign (+305, p = 0.133). In this cohort, a compartment-level report of “no change in SLC40A1” would mislead.

Definition K degenerated again, and the mechanism is plain to see. No macrophage cluster attained a majority under the marker rule, so the composition component under the cluster definition was zero by construction. Cluster 3 was 86.5% resident-like among its 2,328 non-tumour cells and 21.7% among its 4,886 tumour cells. Its pooled fraction fell to 0.426 only because tumour cells outnumbered non-tumour cells within it. Labelling the cluster separately per tissue would not help, since the label would then contain the difference it is meant to measure.

Features of the analysis reduce the weight this failure can carry. Donor 9 required imputation on both sides, so its composition component is zero by construction and the sign-flip test effectively ran on seven donors. Excluding it changed no verdict (SLC40A1 −327, −536 to −103, p = 0.0625). The more important feature is that the gene-wise tests amount very nearly to a single test. The composition component equals Δπ·ē, with Δπ shared across genes within a donor. Components of Kupffer-enriched genes consequently correlate at 0.80 to 0.96 across donors (mean ρ = 0.754 over six genes; effective gene count 1.26), whereas TFRC and SLC11A2, which are not enriched in resident cells, correlate with that group at 0.049. The uniform p = 0.0625 across SLC40A1, CD163 and FTL is therefore a property of the estimator. It follows that the pre-registered Benjamini–Hochberg correction across genes does not control the false discovery rate as claimed, and it is withdrawn. H1 and H3, likewise, are one quantity expressed in two units, with per-donor signs agreeing in seven of eight donors. R5 and Z. Wang et al. (2026) both note the rank-one structure itself. What the present data add is its consequence for multiplicity.

The resident-fraction result was put through two controls, which came out in opposite directions. The first was binomial thinning to a common depth, with the pre-specified rule that shrinkage of less than half would exonerate detection. No such shrinkage occurred (mean Δ −0.233 at 2,000 UMI, −0.225 at 4,000, −0.217 unthinned; **Supplementary Figure S5**). At equal depth, CD5L, MARCO and TIMD4 remained 4.0-, 4.8- and 10.8-fold higher in non-tumour tissue, whilst VSIG4 was near parity at 1.2-fold (**Figure 6f**). The thinned analysis attains p = 0.0469, but this does not rescue H1, which was registered on the unthinned data. The second control concerned the post hoc observation that the change depends on baseline resident fraction, and the observation did not survive it. Across sixteen pooled pairs the Spearman correlation was −0.718 (p = 0.0024) on the absolute scale, yet only −0.409 (p = 0.117) on the log-ratio scale, which the baseline does not bound. That claim is withdrawn. What survives is that composition can explain a difference only where the subset was present. The pooled analysis is exploratory, since both cohorts’ results were already known, and the cohorts are not exchangeable (permutation p = 0.0092 for the difference in mean change).

### R8. The cluster-level label inverts under an exact condition, and the two failure modes of subset labelling are two ends of one dial

The degeneration of Definition K in two cohorts can be explained analytically. Consider a cluster that draws a share w of its cells from the contrasted tissue (a share of cells, not the UMI share π of the decomposition). Its pooled resident-like fraction is F = (1 − w)·f_N_ + w·f_T_, with f_N_ and f_T_ the within-tissue fractions, and the resident label is assigned when F ≥ θ. Where f_N_ ≥ θ > f_T_, the label inverts exactly when

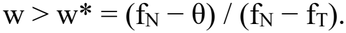

The data satisfy this condition (**Figure 6b**; every cluster in **Supplementary Table S8**). For cluster 3 of GSE326201, f_N_ = 0.865 and f_T_ = 0.217 at θ = 0.50 give w* = 0.563, against an observed w of 4,886/7,214 = 0.677 and F = 0.426. Of all possible values of w, 43.7% would destroy this label.

The condition has properties that matter. The first follows from ∂w*/∂f_T_ being positive, which means a stronger biological effect lowers the threshold. At f_T_ = 0.45 only 12.0% of weights invert the label, at the observed 0.217 some 43.7% do, and with complete loss the threshold falls to (f_N_ − θ)/f_N_ = 0.422. Within a cluster, the label thus fails most readily where the biology is strongest (**Figure 6c**). The second property follows from F being a weighted average. If f_N_ < θ and f_T_ < θ, then F < θ, so a spurious resident label cannot arise. The zero composition component under Definition K is accordingly a floor artefact, and non-zero composition values that others have reported from cluster labels are not inflated by this mechanism.

Within GSE326201, both clusters with f_N_ ≥ θ inverted. The second, cluster 20, did so at w = 0.373 against w* = 0.287, with tumour cells in the minority. Exposure is common. The tumour share of the macrophage compartment has a median of 0.587 across the 26 donors of the three HCC cohorts, and 17 of 26 lie above 0.563. That figure measures exposure and not occurrence, and per-cluster fractions were not retained for GSE245906.

GSE149614 offers the contrast. There Definition K did not degenerate and gave the share of 0.98 that the residency-specific per-cell rules reproduced (R5). Its resident cluster 0 held 2,202 non-tumour and 108 tumour cells, giving w = 0.047 against w* = 0.731. The two cohorts differ about fourteenfold in w and correspondingly in tissue segregation. Adjusted mutual information between cluster and tissue was 0.1313 against 0.0073, seven of nineteen GSE149614 clusters lay above w = 0.9, and all four GSE326201 macrophage clusters lay between 0.37 and 0.68 (**Figures 4b**, **6d**, **6e**). Inversion did occur in GSE149614 clusters 1 and 10. It did not touch the clusters carrying the signal, and it occurred vacuously, since f_N_ there rested on 1 and 19 non-tumour cells. In cluster 7, f_T_ = 0.775 exceeds θ, w* = 4.72, and inversion is impossible.

These observations identify a trade-off. Together with the dependence on marker specificity shown in R5, it is the principal methodological result of this work. Definition K survives when clusters are segregated by tissue and fails when they are mixed. Tissue segregation, however, is what adjusted mutual information quantifies as phenotype leakage, and reducing that leakage is the remedy prescribed for valid within-cluster testing (Sanchez et al., 2026). Turning the dial in the prescribed direction moves the failure without removing it. The diagnostic for one mode is also blind to the other. At 0.0073, far below the 0.05 that marks the favourable range, Definition K degenerated completely. Those thresholds were calibrated on designs in which no population is condition-exclusive, and they were not recalibrated here. The trade-off is a prediction of the algebra, supported by a contrast between two cohorts.

It was then tested, post hoc, on 90 semi-synthetic cohorts built by subsampling the macrophages of the eight paired GSE149614 donors (**Supplementary Methods S8**). The cohorts varied in how many resident-cluster cells tumour retained and in the tumour share of each donor, and each was reclustered at five levels of integration and four resolutions, giving 1,800 clusterings with the original annotation as truth. Integrating by tissue lowered the cluster-tissue AMI from a median of 0.207 without integration to 0.099 at the strongest setting (**Supplementary Figure S6a**). The share of adjacent-liver resident cells lost to inversion rose as AMI fell, but only weakly (Spearman ρ = −0.27). It exceeded 5% in 19% of runs in the lowest tertile of AMI and in 5% of runs in the highest. Where it did, the share under cluster labels fell below the true share in 98% of runs, as the one-directional bias predicts. Inversion was not the main route to that shortfall. Across all runs the cluster-label share for SLC40A1 fell below the true share by a median of 0.24, and the shortfall grew as AMI fell (ρ = 0.66), to a median of 0.48 below an AMI of 0.10 against 0.06 above 0.20 (**Supplementary Figure S6c**). It tracked the admission of non-resident cells into resident-labelled clusters (ρ = −0.53) more closely than loss to inversion (ρ = −0.36), which is the false-positive route of R9. Removing resident cells from tumour, which strengthens the biology, did not increase inversion at the level of the cohort (median loss 0.0015 with none retained against 0.0022 with all retained). Reducing phenotype leakage therefore degraded the composition estimate in these cohorts, largely by admission and partly by inversion. No clustering reached an AMI below 0.05, so the simulation is silent on that range.

### R9. Per-cell labelling errors attenuate the composition component through two of four error rates

The rules of R5 differ in which cells they call resident, and the consequence for the composition component can be written in closed form (**Supplementary Methods S7**). Take any reference partition of the compartment into a resident subset and the remainder, with UMI share π_c_ of the resident subset and expression gap g_c_ between the two subsets in condition c. A per-cell rule labels as resident a fraction a_c_ of the resident UMIs, its sensitivity, and a fraction b_c_ of the remaining UMIs, its false-positive rate. Provided that labelling is unrelated to the decomposed gene within each reference subset, the composition component under the rule is (π̂_T_ − π̂_N_) · ½(κ_N_ g_N_ + κ_T_ g_T_), where π̂_c_ = b_c_ + (a_c_ − b_c)π_c and κ_c_ = (a_c_ − b_c)π_c(1 − π_c_) / [π̂_c(1 − π̂_c)]. The reference component is the same expression with a = 1 and b = 0. Against explicit mixtures at a million random parameter sets, the formula erred by at most 2 × 10⁻¹¹ CPM.

Two consequences follow. The factor κ_c_ never exceeds one, so a rule that errs equally in both conditions can only shrink the composition component, and shrinks it at least by its Youden index a − b. Like the inversion of R8, this failure runs towards loss. When errors differ between conditions, the four rates are far from equally consequential. Each acts on the part of the compartment it can misclassify, so sensitivity matters where the subset is abundant and false positives matter where it is scarce. With the GSE149614 reference values (π of 0.82 in adjacent liver and 0.07 in tumour), a false-positive rate of 0.2 in tumour leaves 0.58 of the component and a sensitivity of 0.6 in adjacent liver leaves 0.31. A false-positive rate of 0.6 in adjacent liver, or a sensitivity of 0.4 in tumour, raises it by no more than 5% (**Figure 7a**, **7b**). Enough false positives in tumour make the labelled subset look more abundant there than in adjacent liver, and the component then changes sign. Inflation needs rates that differ between conditions. In simulation it arose in 7.4% of random parameter sets in which the subset was lost, nine in ten of them with more false positives in the reference condition than in the contrasted one.

**Figure 7.**
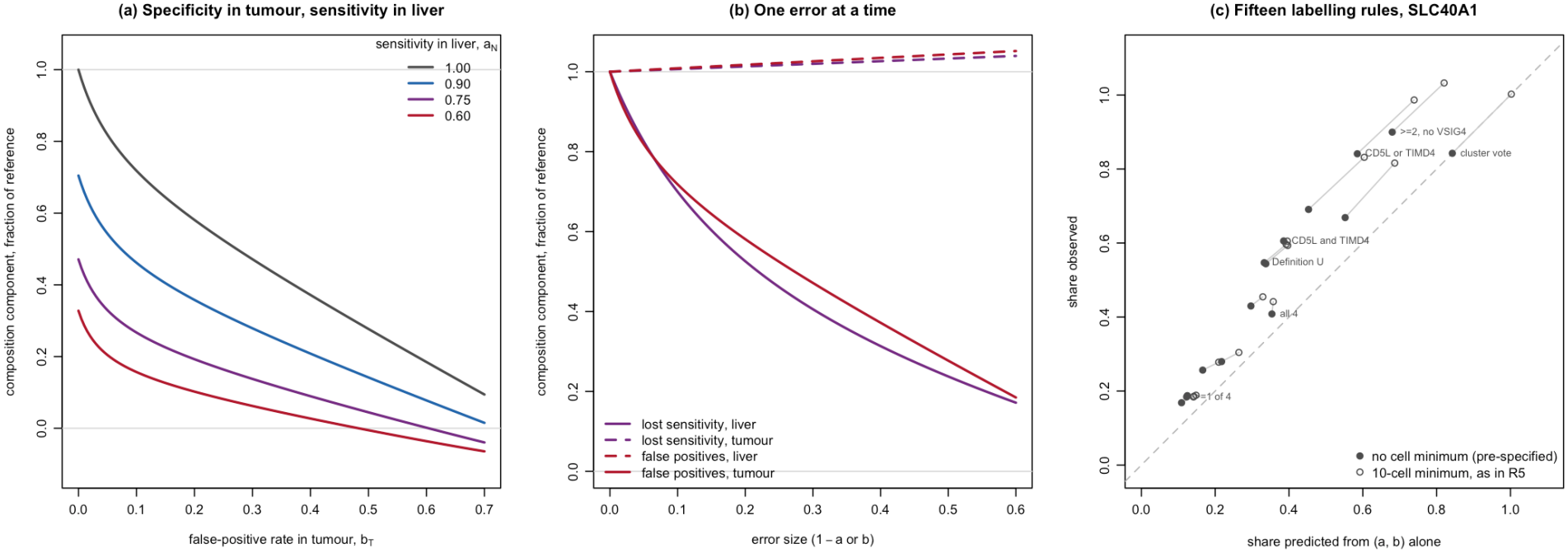
Per-cell labelling errors attenuate the composition component through sensitivity in adjacent liver and false positives in tumour. Post hoc (R9). Curves in (a) and (b) come from the closed form of Supplementary Methods S7, evaluated at the GSE149614 reference values for SLC40A1 under the cluster rule (resident UMI share 0.82 in adjacent liver and 0.07 in tumour; resident and non-resident expression 1,863 and 567 CPM in adjacent liver, 1,347 and 773 CPM in tumour; eight donors pooled, without ambient correction). The vertical axis is the composition component under the rule as a fraction of that under the reference. (a) False-positive rate in tumour (b_T_) at four sensitivities in adjacent liver (a_N_), with the same sensitivity in tumour and no false positives in adjacent liver. Below zero, the labelled subset appears more abundant in tumour than in adjacent liver and the component changes sign, at b_T_ of 0.81, 0.72, 0.60 and 0.48 for the four sensitivities. (b) One error at a time, all others ideal. Lost sensitivity in adjacent liver and false positives in tumour (solid) attenuate the component. The same errors in the other tissue (dashed) raise it slightly. (c) Share predicted from each rule’s measured sensitivity and false-positive rate, against the share observed on the same counts, for the fifteen rules of the family other than the cluster rule. Filled points, the pre-specified analysis without a cell minimum. Open points, the same with the ten-cell minimum of R5, joined to their filled counterparts. Dashed line, identity. All rules lie on or above it.

A check against the data was specified before it was run. With the cluster rule as reference, each of the fifteen other rules had its two rates measured in each condition, and the SLC40A1 share was predicted from those rates alone. The rates sort the rules as R5 described. The rules with the lowest shares (0.17–0.26) labelled 63–67% of non-resident tumour UMIs as resident. Removing VSIG4 from Definition U cut that rate from 0.21 to 0.01. The strictest rules (0.45–0.59) made almost no such errors but missed 40–47% of resident UMIs in adjacent liver. Across rules, the predicted share ranked the observed share with Spearman ρ = 0.97 (**Figure 7c**). Its magnitude was another matter. Every prediction fell below the observed value, by up to 0.26 for the rule requiring CD5L or TIMD4, so the pre-specified criterion for calling the shares predicted, a largest error of 0.10, was not met. The shortfall has a visible source. The cells a rule admits from non-resident clusters are not a random sample of those clusters. In tumour, non-resident-cluster cells carrying CD5L or TIMD4 expressed SLC40A1 at 1,506 CPM, against 592 CPM in the rest of their clusters and 1,347 CPM in the resident clusters. Such cells carry part of the expression gap instead of diluting it. The formula therefore orders the rules correctly and overstates how far each attenuates the share. As specified, the check used counts without ambient correction or a cell minimum. With the ten-cell minimum of R5, the ranking held (ρ = 0.98, largest error 0.25).

## Discussion

### Reconciling opposing accounts of Kupffer-cell iron in steatohepatitis

Two recent studies assign opposite iron phenotypes to the resident Kupffer cell in steatohepatitis. Zhang et al. (2024) report iron deposition and ferroptosis. K. Wang et al. (2026), on the other hand, report repressed iron metabolism and reduced labile iron, and they attribute the discrepancy partly to the specificity of the iron probe used in the former study. The present data bear on this disagreement without resolving it. Within Kupffer cells in cirrhosis, the storage programme did not increase (−0.86, p = 0.26), although an increase is the transcriptional prediction most readily derived from an accumulation account. The heme-handling programme declined within those cells instead (−1.36, p = 0.029). This fits the deficiency account. It does not refute the other account, whose evidence is protein- and labile-iron-based and drawn largely from mice, since ferritin protein can rise without its transcript when the iron-responsive element system acts post-transcriptionally (Rouault, 2002). The fall in NCOA4, the ferritinophagy receptor, would suit the deficiency account mechanistically. It was observed, however, in established cirrhosis and not in the pre-cirrhotic stages that K. Wang et al. (2026) studied, and it did not replicate in the single-nucleus cohort. It therefore remains a hypothesis.

For this paper, the point of contact that matters lies elsewhere. At the level of the total macrophage compartment, what changes most is the number of resident Kupffer cells, more than the iron programme of any individual cell. Both studies measure resident cells specifically and are insulated from this confounder. Bulk or total-macrophage comparisons are not.

### Reinterpreting the hepcidin-ferroportin axis in HCC

Hu and Wu (2021) reported from single-cell data that HAMP is downregulated in malignant hepatocytes and that an SLC40A1-expressing macrophage subset present in para-carcinoma tissue is absent from tumour. They interpreted this as disruption of HAMP-SLC40A1 signalling. Both observations replicate here. The decomposition shows, however, that the second one concerns cell numbers and not signalling. Composition accounted for 0.98 of the SLC40A1 difference under the cluster definition and under the residency-specific per-cell rules, and removing resident-like cells left no difference. The two ends of the putative axis did not covary across donors either (ρ = −0.26). With eight donors, and with coupled quantities free to differ in dynamic range or timing, this constrains the hypothesis without refuting it. The “disruption” is better described as two parallel consequences of malignant transformation, namely the loss of hepcidin-competent hepatocytes and the loss of ferroportin-high resident macrophages. An interruption of signalling was not observed.

### Tumour-associated macrophages are not iron donors in these data

The pre-registered hypothesis that tumour-associated macrophages export iron to malignant cells was not supported. With or without resident-like cells, the iron-export polarity index did not rise in tumour. The data sit closer to the iron-restriction account of Sun et al. (2021), in which tumour cells outcompete macrophages for transferrin-bound iron. Transcription is not flux, though. The defensible conclusion is the negative one, that these data provide no transcriptional evidence of a donor phenotype.

### The composition share is a property of the labelling rule and the protocol as much as of the biology

The most consequential result of this study is methodological. It emerged from a failed replication and was sharpened when the labelling rule was examined in response to review. In the HCC cohort that retains resident Kupffer cells, the SLC40A1 composition share was 0.98 under the cluster definition and 0.55 under the uniform rule. Across fourteen per-cell rules it spanned 0.17 to 1.02, a spread governed by marker specificity in the contrasted tissue (R5). For SLC40A1, though not for HMOX1, the interval of each share is as wide as the gap between definitions. A second intact-tissue cohort passed a pre-registered feasibility gate and reproduced the direction of the effect but not its significance. The question can thus be answered in such material, but it remains open. In the CD45-sorted cohort, where resident cells are effectively absent, the share fell to 0.017 and the difference reversed in sign. A decomposition can attribute a difference to the loss of a subset only where that subset is present in the reference condition.

That CD45 selection and warm dissociation caused this absence is an inference. Two observations support it, the known fragility of Kupffer cells under such protocols and the retention of MARCO and VSIG4 alongside the loss of CD5L and TIMD4. No matched cold-dissociation preparation of the same livers exists, however. A donor-level biological explanation cannot be excluded, even if it is hard to reconcile with retention in the other three cohorts. The recommendation stands regardless. The presence of the subset must be demonstrated before its loss is quantified, using residency markers that tumour-associated macrophages do not share. VSIG4 is not such a marker.

### What the subset definition decides, and why reducing phenotype leakage does not remove the problem

The cluster-level label fails by an exact mechanism (R8). A cluster that is genuinely resident-like in the reference tissue loses its label once the share of its cells from the contrasted tissue exceeds w* = (f_N_ − θ)/(f_N_ − f_T_). Because w* falls as f_T_ falls, a given cluster loses its label most readily where the biology is strongest, although in semi-synthetic cohorts this did not make inversion more common overall (R8). And because a weighted average of two sub-threshold fractions cannot exceed the threshold, the bias runs in one direction only. Non-zero composition values that others have reported from cluster labels are therefore not inflated by it, and the criticism should go no further than that.

The two ways a subset label can fail appear to be two ends of one adjustment. The coarseness of cluster-level labels has long been recognised (Dann et al., 2022). Sanchez et al. (2026) characterised how clustering may absorb the phenotype under test, with adjusted mutual information as the diagnostic and phenotype-independent integration as the remedy, and condition-aware clustering has even been proposed deliberately to recover sensitivity (Maity & Teschendorff, 2023). Here the cluster rule survived where clusters were segregated by tissue and degenerated where they were mixed. Segregation by condition is what the diagnostic quantifies as leakage. Reducing leakage consequently moves the failure without removing it, and at 0.0073, well inside the favourable range, the cluster rule failed outright. The leakage thresholds were calibrated on designs in which no population is condition-exclusive, and they were not recalibrated here. In 1,800 semi-synthetic clusterings drawn from one cohort, the trade-off held but was weak for inversion itself, and the larger cost of reducing leakage came from non-resident cells drawn into resident-labelled clusters (R8). Whether that pattern holds in other tissues, and below an AMI of 0.05, which those cohorts never reached, needs real cohorts spanning a range of segregation, with per-cluster fractions retained.

An a priori per-cell rule, applied without reference to cluster or condition, is immune to both failures. It makes the subset depend on its markers instead, in two respects. Detection was not the driver, as thinning every cell to identical depth left the resident-fraction decline intact. Specificity was. VSIG4, expressed by tumour-associated macrophages, admitted them to the resident subset and lowered the ferroportin share from 1.02 to 0.55. Across panels and thresholds, the share moved by a margin comparable to the one the per-cell rule removes. Once restricted to markers that tumour-associated macrophages do not share, the per-cell rule agreed with the cluster rule (0.98 against 0.98), which places the earlier discrepancy in the panel and not in the granularity. The depth-matched comparison doubles as a screen for specificity, because a marker at parity after depth matching does not distinguish the subset. Had it been applied before the decomposition, it would have flagged VSIG4. Any study adopting a per-cell rule thus takes on an obligation to show that neither the detection nor the specificity of its markers drives the answer.

R9 gives that obligation a definite form. Of the four error rates a per-cell rule can have, two carry almost all of the attenuation, namely its sensitivity where the subset is abundant and its false-positive rate where the subset is scarce. A rule that errs equally in both conditions can only shrink the composition component, so per-cell rules share the one-directional bias of cluster labels while reaching it by another route. Measured against the cluster rule, the error rates ranked the fifteen other rules of the family almost exactly. They did not fix the size of each share, because the cells a rule admits from non-resident clusters are themselves enriched for ferroportin. The formula is therefore a guide to which rules to distrust before a decomposition is run, and not a correction to apply after it.

These results sit beside the closest prior finding without duplicating it. In blood, Feng (2026) showed that how much of a donor-level signal counts as composition depends on how finely the cell-type labels are drawn, and recommended that every composition control state its resolution. The present data agree that the attribution belongs to the labels and not to the tissue. They place the dependence on a second axis, however. All fourteen per-cell rules share one granularity, yet across them the ferroportin share ran from 0.17 to 1.02, tracking how specific the markers were in the contrasted tissue. The error rates measured for each rule were enough to rank that whole range (R9). Once specificity was secured, the per-cell and cluster rules converged. Stating the resolution is therefore necessary but not sufficient, since a panel that is permissive in the contrasted condition moved the answer here with no change in resolution at all. The two studies also measure different things. Feng reports the predictive skill of donor-level representations, whereas the share here is an exact additive partition of a mean difference, so the magnitudes on the two scales should not be compared directly.

### Eight genes are approximately one test

The composition component multiplies a weight change, identical across genes within a donor, by an expression level. Every gene enriched in the subset therefore re-tests the same per-donor quantity under a different multiplier. Composition components of Kupffer-enriched genes correlated at 0.80 to 0.96 across donors, an effective gene count of 1.26. The identical p-values across three genes in the second replication are thus a property of the estimator, not three concordant findings. Three consequences follow. First, Benjamini–Hochberg correction across genes within a decomposition panel does not control the false discovery rate under this dependence, and it has been withdrawn (Benjamini & Hochberg, 1995). Second, the number of significant genes is not a measure of evidence. Third, the registered composition component for ferroportin and the decline in resident fraction are one quantity in two units, and they cannot count as independent hypotheses.

Z. Wang et al. (2026) derived the rank-one structure for bulk expression. For them it holds approximately, for the covariance of bulk expression after linearisation, whereas here it holds exactly for the composition component itself. Their inference rests on gene-set tests, with multiplicity corrected across other families. The two consequences added here therefore did not arise in their design, these being the invalidity of gene-wise correction within a decomposition panel and the equivalence of gene-level composition testing with differential abundance testing. They identify three conditions that amplify the composition term, a minority target population, a stimulus that shifts other populations, and a gene set built from markers of a rare state. Resident Kupffer cells in liver meet all three, although liver is not among their examples.

The pattern across genes still carries information. TFRC and SLC11A2, which are not enriched in resident cells, correlated with the Kupffer-enriched group at only 0.049, a selectivity that a shared weight change cannot produce. Because the unit throughout is the donor, the primary tests do not treat genes as units of replication. The gene-wise correction now withdrawn was the one exception. Z. Wang et al. (2026) show what that choice can cost. In their Table S21b, one contrast estimated with animals as the unit, in place of genes, gave almost the same effect with an interval ten times wider.

### Implications for the analysis of macrophage iron genes in single-cell liver data

The foregoing supports a short set of requirements for studies of this kind. The last four are rarely met in the current literature.

1. *Correct for hepatocyte ambient RNA, and report the contamination fraction together with the number of samples at the imposed bound.* Albumin was detected in 68–100% of cells annotated as macrophages, and correction removed 94% of CP and 82% of STEAP3 signal in the single-nucleus cohort.
2. *Avoid, or separately justify, genes that hepatocytes also express.* CP, HAMP and STEAP3 are vulnerable, as are TFRC and SLC40A1 to a lesser degree. HMOX1 (hepatocyte detection 0.05) and CD163 (0.15) are not. Of these two, HMOX1 should be preferred, since CD163 is compromised by the circularity described in requirement 6.
3. *Account for specimen type.* In GSE202379 the strongest apparent stage association disappeared once specimen type was held constant (ρ = 0.43 → 0.06).
4. *Separate composition from state explicitly, instead of comparing total macrophages between conditions.* Every apparent “reprogramming” in HCC proved to be wholly or largely a change in which macrophages were present.
5. *Report composition shares as ranges across labelling rules, with intervals, and report the quantities that decide them.* State the resolution of the labels (Feng, 2026) and the markers that define them. Where a cluster-level label is used, give the within-tissue fractions and the tissue share of each candidate cluster. Those three numbers determine whether the label survives.
6. *Do not place a marker gene inside a score on which the subset is then tested.* Here CD163 is both a labelling marker and a heme-module member in two cohorts, and it is never used as a primary quantity.
7. *If a per-cell rule is used, build it from markers specific to the subset in both conditions, fix it in advance, and show that neither detection nor specificity drives the result.* Report each marker’s detection between conditions after depth matching, the share with each marker omitted in turn, and the leakage statistic. A low leakage value does not show that cluster-level labelling would have been safe.

### Methodological failures worth reporting in their own right

The first failure concerns ambient correction on sorted data. The SoupX-style estimator (Young & Behjati, 2020) presupposes a dominant population whose transcripts define the soup. The CD45-sorted cohort lacks hepatocytes, so its soup is immune-cell RNA, and macrophages express the hepatocyte panel above the sample mean, with SERPINA1 contributing 53% of panel signal. In all twenty samples the unconstrained estimate lay between 2.0 and 7.5. The conventional bound conceals this. At 0.5, all forty pseudobulks were pinned at the bound, so half of every library was removed in what looks like an ordinary strong correction. The estimator should be checked against its domain before it is constrained, and the number of samples at the bound should be reported. In the intact-tissue replication cohort, the same estimator exceeded unity in only 3 of 30 pseudobulks. This points to the missing hepatocyte anchor and not to a general defect.

The second failure concerns ferritin subunits. In the first replication cohort, FTL rose and FTH1 fell in non-resident macrophages, producing a large shift in the light-to-heavy ratio with only a modest change in total ferritin. Only the heavy chain carries ferroxidase activity. Summing the subunits into one storage score, as is common and as was done here, therefore discards the distinction between sequestration and ferroxidase capacity. The two subunits should be reported separately.

## Limitations

The ambient correction was incomplete. The contamination fraction reached its upper bound in 28/59 samples in GSE202379, 10/29 pseudobulks in GSE136103, and 4/18 macrophage pseudobulks in GSE149614. No empty droplets were available to anchor the soup profile, and contamination was lower in tumour in six of eight donors. Nevertheless, the composition findings were unchanged without correction (R1), suggesting that residual contamination may affect effect sizes but does not explain the observed composition pattern.

The cohorts were small: eight paired donors in the primary HCC analysis, four per group in cirrhosis, and as few as two donors in some MASLD stages. Minimum attainable p-values are therefore reported throughout. At eight donors, the percentile intervals for shares achieve approximately 93% rather than 95% coverage (**Supplementary Methods S6**). Pooling does not resolve this limitation: the two intact-tissue HCC cohorts differed in baseline resident fraction (0.773 vs 0.350; permutation p = 0.0092 for the difference in mean change) and were pooled only after both results were known.

Transcriptional measurements do not directly reflect iron status. None of the assays measured labile iron, ferritin protein, or iron flux, and post-transcriptional regulation through the iron-responsive element system further limits interpretation (Rouault, 2002). Thus, the transcriptional null cannot adjudicate between the protein-level findings of Zhang et al. (2024) and K. Wang et al. (2026).

The composition hypothesis remains unconfirmed. It emerged post hoc from an eight-donor cohort, and both confirmatory attempts failed: the first in a cohort unsuitable for the test and the second in a cohort that passed the feasibility gate. The latter failure was attributed to power rather than direction. Although the ferroportin composition component was negative with an interval excluding zero, and five of eight donors changed in the predicted direction, the minimum attainable p-value was 0.0625. Neither finding establishes nor refutes the hypothesis. Confirmation requires at least twelve paired donors from comparable cohorts, without CD45 selection and with resident-cell presence verified before registration of the decomposition.

Finally, subset annotations were generated in-house for three cohorts and adopted from the original depositors for two. The aetiological contrasts were too small for meaningful evaluation.

## Conclusion

In cohorts that preserve resident Kupffer cells, differences in macrophage iron-handling transcription between healthy, cirrhotic and malignant liver are largely attributable to which macrophages are present, and much less to reprogramming within them. The intrinsic component is confined mainly to the heme programme. That attribution is not a fixed quantity. For ferroportin it ranges from 0.17 to 1.02 across labelling rules within one cohort, and in a cohort lacking resident cells it falls to 0.017, with the difference changing sign. Analyses that compare total macrophages without correcting for ambient RNA, accounting for specimen type and separating composition from state can therefore report reprogramming that is not there. They can also miss it in a cohort that has lost the relevant cells. The deeper difficulty lies in how the subset is delimited. A cluster-level label inverts under an exact condition, and integration that protects against phenotype leakage lowers the composition estimate, through that inversion and, more often, by drawing non-resident cells into resident-labelled clusters. A per-cell rule fixed in advance escapes both failures but relocates the question to the detection and specificity of its markers. On these data, specificity moved the answer nearly as far as the labelling failures did. Unlike them, it can be checked before the decomposition is run.

## Declarations

### Data availability

This study analysed only publicly archived data. No new specimens were collected and no new sequencing was performed. The datasets are available from the Gene Expression Omnibus under accessions GSE202379, GSE136103, GSE149614, GSE245906 and GSE326201; the excluded cohort is GSE151530. No restricted or individually identifying data were accessed.

### Code availability

All analysis scripts, the dated pre-registration documents, the deviation logs, and the result tables underlying every figure and every supplementary table are distributed with this manuscript and deposited at Zenodo (version 1.2.0, https://doi.org/10.5281/zenodo.25315416; all versions, https://doi.org/10.5281/zenodo.25303417). **Supplementary Tables S1** to **S10** are supplied as a single workbook, Supplementary_Tables.xlsx. Each figure is produced by a named script that reads only the deposited result tables, so every panel can be regenerated from the archive without re-running the primary analyses.

### Pre-registration

Each work package was governed by a dated pre-registration document written before the analysis it governs, each stating what had and had not been seen when it was written. These documents, and the deviation logs appended to them, are distributed with the analysis code rather than lodged with a registry, and their dates are stated in the Methods. They were first deposited publicly, with the analysis code, on 17 December 2026 (Zenodo, version 1.0.0, DOI 10.5281/zenodo.25303418), after the analyses they govern had been completed; the deposit therefore fixes their content from that date but cannot independently attest the earlier dates on which each was written, which rest on the dates recorded in the documents themselves. Every registered outcome is reported irrespective of direction, including the two confirmatory replications that failed.

### Ethics

Not applicable. The study is a re-analysis of de-identified, publicly archived human data for which the originating studies obtained consent and ethical approval.

### Competing interests

The authors declare no competing interests.

### Funding

This work received no specific funding.

### Author contributions

Lawrence Billy Vasco Djama: conception, analysis, interpretation, and writing. Jeremia Frandy Apitalau: analysis, interpretation, and writing.

### Use of AI assistance

The authors used Claude (Anthropic) as an analytical and editorial assistant throughout this work. Under the authors’ direction, Claude wrote and debugged the analysis scripts, helped retrieve and check the cited literature, and constructed the figures. Claude also produced the first draft of the text in every section of the manuscript. The authors revised these drafts, and a final stylistic revision, which shortened sentences and varied their structure without changing any value or claim, was carried out with Claude. Claude was further used to audit the manuscript for internal consistency. All pre-registration decisions, hypotheses, inclusion and exclusion criteria, and interpretations were made by the authors. Lawrence Billy Vasco Djama checked every reported numerical result against the primary data and the analysis outputs. Both authors take full responsibility for the content of this manuscript, including any errors.

## Supplementary figure legends

**Supplementary Figure S1.**
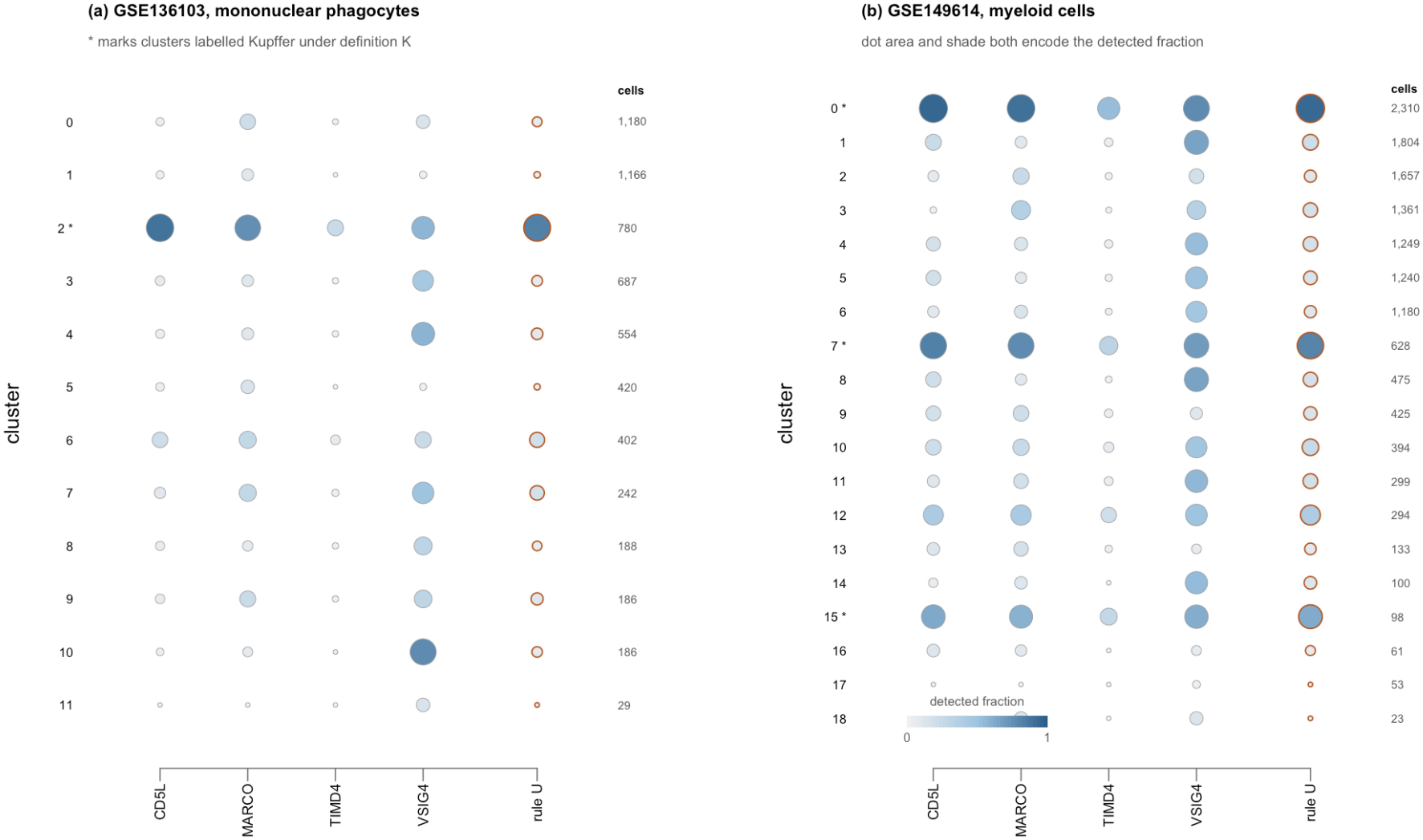
Residency-marker detection by cluster in the two discovery cohorts. Detected fraction of each residency marker per cluster (dot area and shade), with the fraction meeting Definition U in the rightmost column and cluster sizes at right. (a) GSE136103 mononuclear phagocytes, with asterisks marking Definition K Kupffer clusters. Only cluster 2 detects all four markers highly, and it is the cluster Definition K selects. (b) GSE149614 myeloid cells (Kupffer-like clusters 0, 7, 15). Several clusters show intermediate VSIG4 detection without the other markers, the pattern that recurs in Supplementary Figure S5a.

**Supplementary Figure S2.**
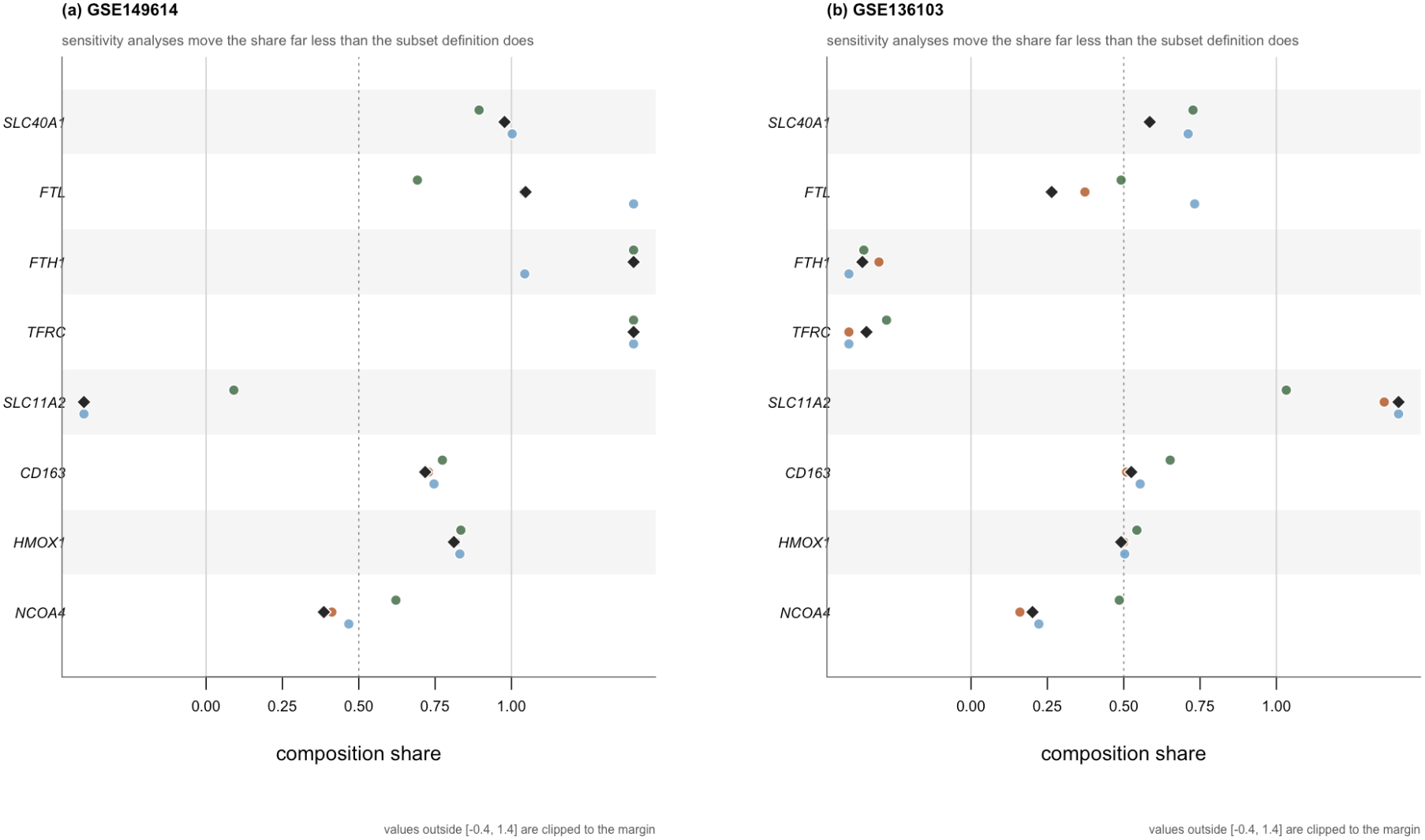
The composition share is robust to analysis choices but not to the subset definition. Composition share per gene under the primary analysis (black diamond) and each pre-specified sensitivity analysis (no_ambient, cell_weights, fine_subsets, KC_SAM_only) in (a) GSE149614 and (b) GSE136103. These choices usually move the share by less than 0.2, against the full-interval movement produced by the subset definition alone (Figure 5c). Values outside [−0.4, 1.4] are clipped.

**Supplementary Figure S3.**
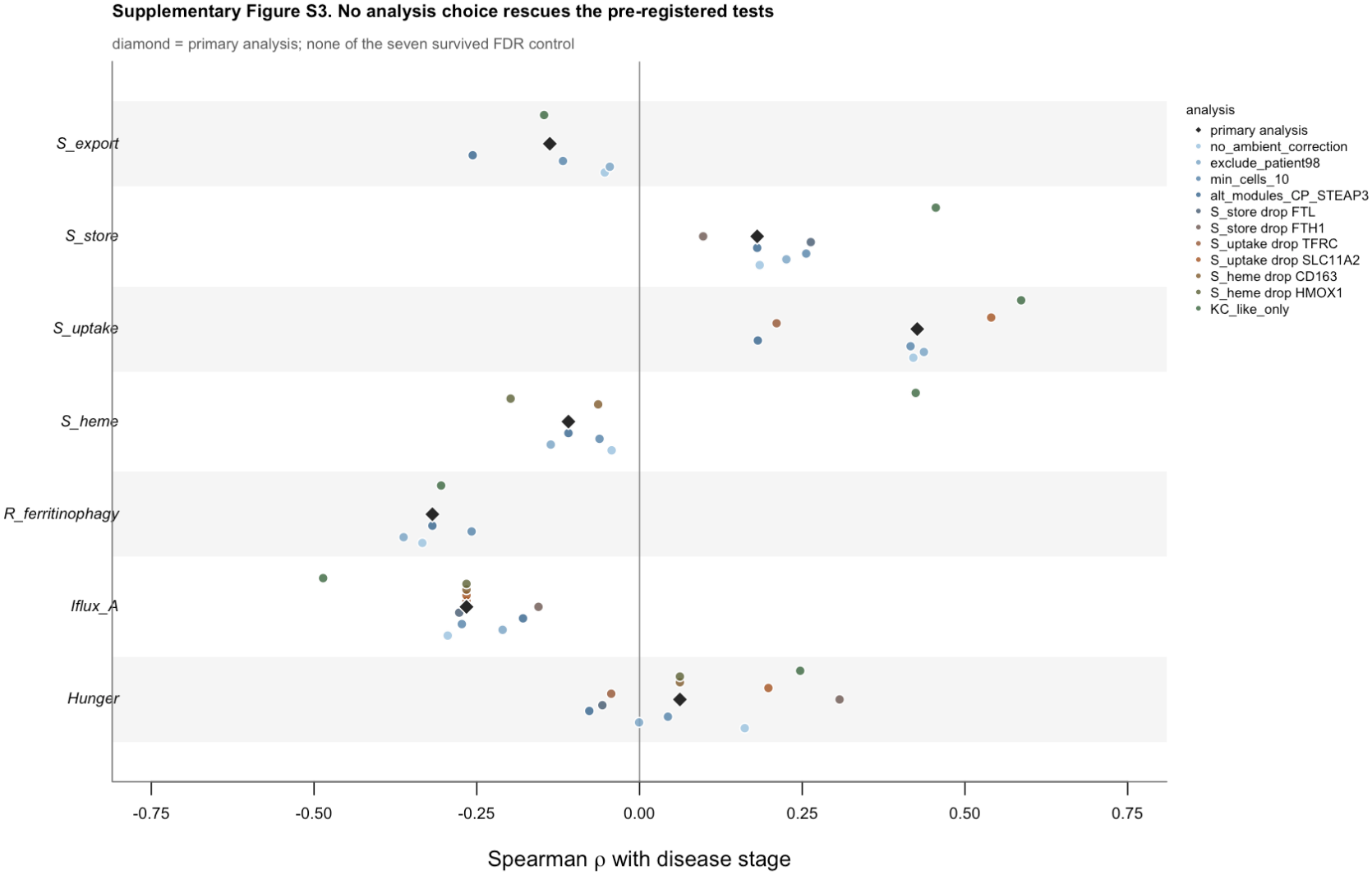
No analysis choice rescues the pre-registered tests in GSE202379. Spearman correlation between each module score and stage under the primary analysis (black diamond) and eleven sensitivity analyses: no ambient correction, exclusion of one atypical donor, a lower minimum-cell threshold, the module definition including CP and STEAP3, seven leave-one-gene-out variants, and restriction to Kupffer-like cells. No variant yields an association surviving false discovery rate control across the seven registered tests.

**Supplementary Figure S4.**
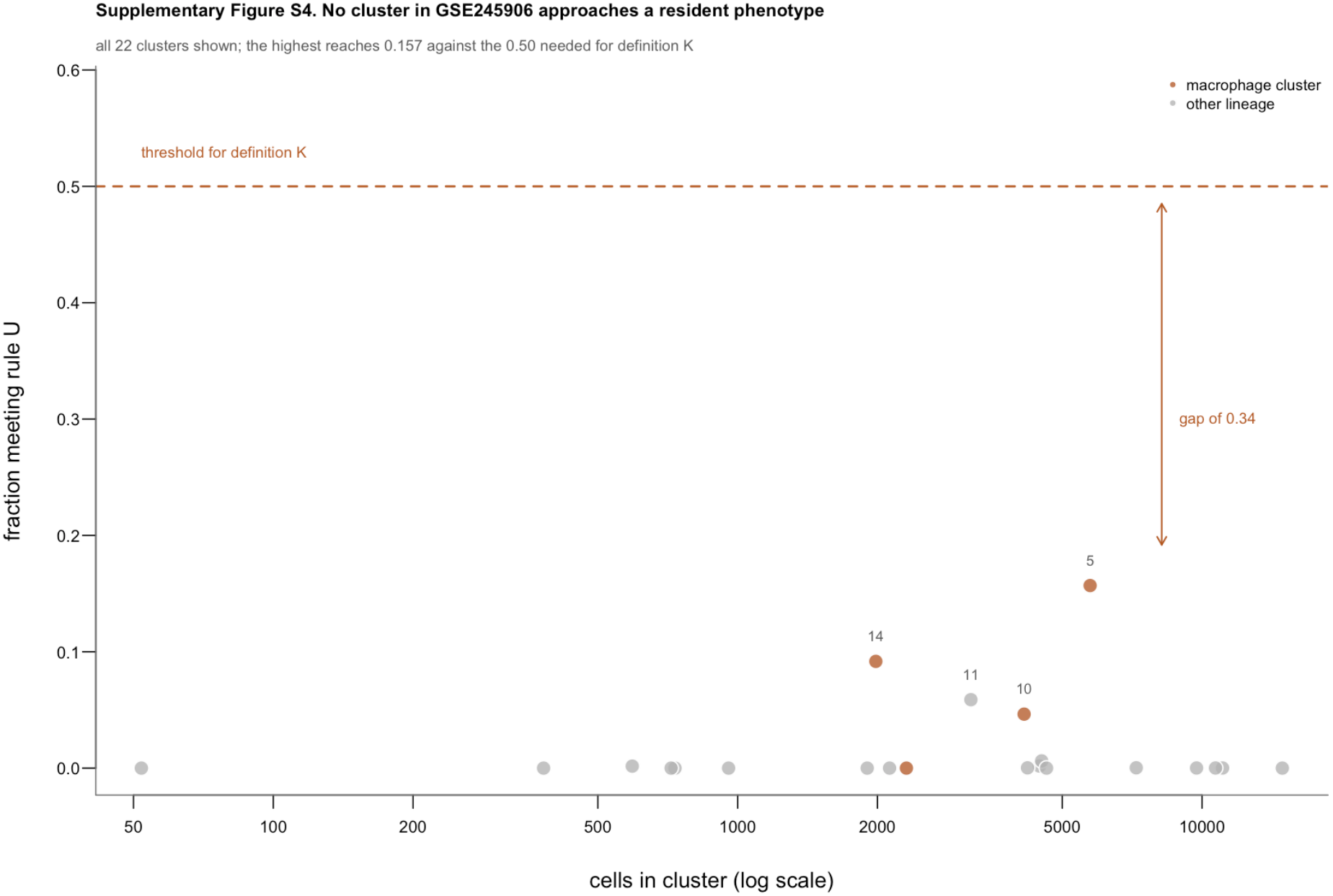
The first replication cohort contains no cluster that could be labelled resident. Fraction of cells meeting Definition U against cluster size (log scale) for the twenty-two clusters of GSE245906, macrophage clusters distinguished. The dashed line marks the 0.50 majority required by Definition K. The highest fraction is 0.157, so Definition K cannot label a resident subset in this cohort (R6).

**Supplementary Figure S5.**
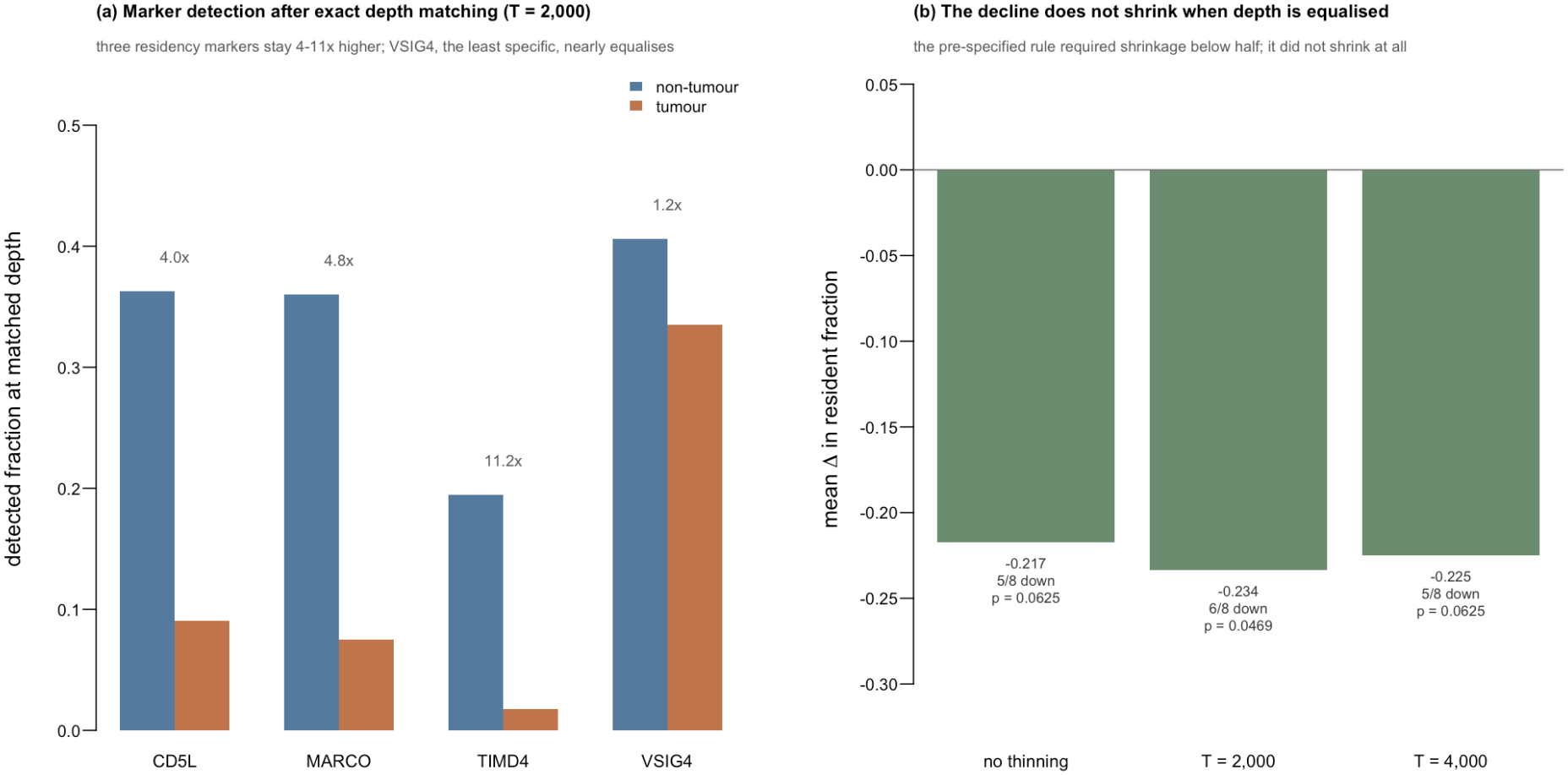
Equalising sequencing depth does not remove the resident-fraction decline in GSE326201. (a) Detected fraction of each residency marker in non-tumour and tumour macrophages after binomial thinning of every cell to 2,000 counts. Three markers remain four- to eleven-fold more frequently detected in non-tumour tissue, whilst VSIG4 nearly equalises. (b) Mean change in the Definition-U resident fraction across the eight paired donors without thinning and at two thinning depths, with donors declining and exact sign-flip p-values. The pre-specified rule exonerated depth if the effect shrank by less than half, and it did not shrink. The analysis is post hoc with respect to R7 and was specified, with median depths already seen, before thinning was run.

**Supplementary Figure S6.**
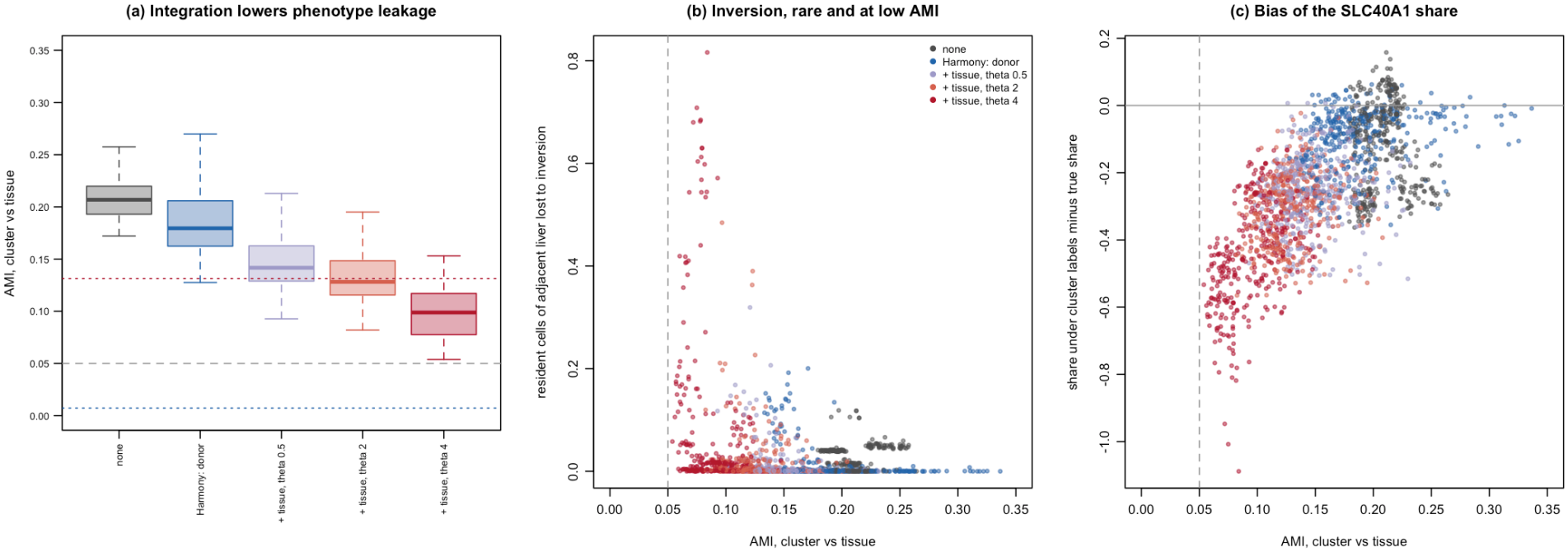
In semi-synthetic cohorts, integration that lowers phenotype leakage lowers the composition share. Post hoc (R8, Supplementary Methods S8). Ninety cohorts subsampled from the macrophages of the eight paired GSE149614 donors, each reclustered at five integration levels and four resolutions (1,800 clusterings). (a) Adjusted mutual information between cluster and tissue by integration level, pooled over resolutions. Dotted lines, the observed values in GSE149614 (red, 0.1313) and GSE326201 (blue, 0.0073). Dashed line, 0.05. (b) Share of the resident cells of adjacent liver, under the original annotation, that sit in clusters whose label inverted. (c) SLC40A1 composition share under cluster-majority labels minus the share under the original annotation. Colours as in (b).

## Supplementary table legends

**Table S1. Cohort and sample characteristics**

*The six cohorts, their role, design, assay, and whether the depositors applied immune selection, together with the number of donors in the series and the number analysed here, and the ambient contamination summary for each. Donor counts and assay details are as stated in Supplementary Methods S1, whereas the ambient figures are computed in this work. Six rows.*

**Table S2. Ambient contamination estimate per library**

*The estimated ambient fraction for all 162 libraries across the four cohorts for which it was computed, with the donor, cell count and depth, and a flag marking libraries whose unconstrained estimate met or exceeded the 0.50 clamp. The flag is given because the clamp conceals the violation: in GSE245906 all twenty libraries are at the bound, with unconstrained estimates between 2.0 and 7.5, which is why uncorrected counts were primary for that cohort under the pre-registered conditional rule.*

**Table S3. Fraction of counts removed by the ambient correction, per gene**

*Raw and corrected totals with the fraction removed, for the iron-handling genes, the two genes excluded on this basis, and the hepatocyte markers that serve as the positive control. CP and STEAP3 lost 94% and 82% of their counts respectively, which is the ground on which they were excluded from the modules.*

**Table S4. Cluster-level annotation and resident-marker detection**

*For every cluster in the first replication cohort: cell count, majority lineage and its fraction, the assigned label, and the fraction of cells meeting the per-cell resident rule. No cluster reaches the 0.50 threshold that Definition K requires. The highest is 0.157, a gap of 0.34. This is the feasibility-gate failure of Figure S4, and it is why that cohort’s failures cannot be read as a refutation of the composition account.*

**Table S5. Per-donor iron-module scores, discovery cohort GSE202379**

*Module scores for each of the 32 donors contributing at least twenty macrophages, with stage and macrophage count. Stages 1 to 3 are needle biopsies and stages 4 to 5 are resections. The apparent uptake trend across stages is therefore confounded with specimen type, as Figure 2 and Table S2 together make clear.*

**Table S6. Pre-registered confirmatory hypotheses and their outcomes**

*All ten registered hypotheses across the two confirmatory replications, each with the quantity tested, its p where a test applies, whether the mechanical criterion was met, whether the outcome was withdrawn, and the outcome as reported. In the first replication all five are reported as not met, one of them after withdrawal. The column recording the mechanical criterion is left at its original value so that the audit trail remains visible. In the second, three were not met and two could not be assessed, because the share-reporting rule introduced in response to the first replication forbids reporting a share when the total difference is not bounded away from zero. The table also records that H1 and H3 are one test in two units and not independent hypotheses. This error in the pre-registration is disclosed in the deviation log, and for that reason the registered Benjamini–Hochberg adjustment is not reported.*

**Table S7. Composition and state decomposition, all analyses**

*Delta, composition and state components with confidence intervals and exact p-values for all eight iron genes, in every cohort, under both subset definitions, and in both replications, 56 rows in all. The composition share is deliberately not tabulated. It is reported in the manuscript only where delta is bounded away from zero, and supplying it for every row would invite the ill-conditioned reading the Methods proscribe. Shares with donor-bootstrap intervals, flagged for interpretability, are given for four genes in Table S10. Gene-wise Benjamini–Hochberg q-values are not reported, the composition tests within a panel being nearly perfectly dependent (Methods).*

**Table S8. Degeneracy condition for the cluster-level label, per cluster**

*For 23 clusters across two cohorts: the per-cell resident fractions in the non-tumour and tumour parts, the tumour share, the threshold at which the cluster-level label inverts, the resulting majority vote, and whether inversion occurs. The condition is exact and deterministic, not statistical. A reader can therefore check the central claim of this paper by arithmetic, without having to trust an estimate.*

**Table S9. Labelling-rule family for the resident subset, GSE149614 (post hoc)**

*Decomposition of the tumour-adjacent difference for SLC40A1, FTL, HMOX1 and CD163 under seventeen labelling rules applied to the same 9,881 macrophages: the cluster rule (Definition K), its majority-vote counterpart under Definition U, a hybrid, and fourteen per-cell rules varying the marker panel and threshold. For each rule and gene the table gives the components, exact p-values, the composition share with its 95% donor-bootstrap interval, paired intervals for the difference from Definitions U and K, and the number and median fraction of resident-like cells in each tissue. The analysis was added after review and was specified in a dated document before any variant was run.*

**Table S10. Donor-bootstrap intervals for composition shares, all cohorts (post hoc)**

*Composition shares of SLC40A1, FTL, HMOX1 and CD163 under Definitions K and U in the four cohorts with a decomposition, each with 95% intervals for the total difference and the share, and a flag recording whether the share is interpretable under the reporting rule of the Methods. A second block gives the paired difference between the two shares. Shares of exactly zero under Definition K in the two replication cohorts reflect degeneration of the cluster label and are zero by construction.*

## Supplementary Methods

### Supplementary Methods S1. Cohort descriptions

**GSE202379** comprises single-nucleus RNA sequencing of human liver across the metabolic dysfunction-associated steatotic liver disease (MASLD) spectrum in 47 donors (Gribben et al., 2024). The donors span histologically normal liver, MASLD, metabolic dysfunction-associated steatohepatitis (MASH), MASH with cirrhosis, and end-stage disease. The authors’ coarse ten-class annotation, stored in the deposited object as cell.annotation, was adopted without modification. It yielded 3,014 macrophage nuclei, and 32 of 47 donors contributed at least 20 of them. In this cohort, disease stage is fully confounded with specimen type. Intermediate stages are represented by needle biopsies, whereas the normal and end-stage groups derive from multi-lobe surgical or explant tissue. All stage-wise comparisons are therefore reported alongside a within-biopsy analysis that holds specimen type constant.

**GSE136103** comprises single-cell RNA sequencing of healthy and cirrhotic human liver (Ramachandran et al., 2019). Mononuclear phagocytes were annotated in-house (below). Quality control reduced 37,306 cells to 36,954, and annotation then gave 780 Kupffer cells (KC), 2,952 tissue monocytes (TMo), and 428 scar-associated macrophages (SAM).

**GSE149614** comprises single-cell RNA sequencing of primary and metastatic hepatocellular carcinoma (HCC) sampled from four tissue sites (Lu et al., 2022). Only primary tumour and paired adjacent non-tumour liver were used here. The eight donors contributing usable tumour-normal pairs constitute the paired analysis population.

**GSE245906**, the confirmatory cohort, comprises CD45-sorted innate immune cells from ten donors with paired HCC and non-tumour liver, totalling 96,229 cells (46,420 tumour and 49,809 non-tumour) (Giraud et al., 2024). The depositors’ own analysis concerned immunosuppressive myeloid subsets and not resident macrophages. The CD45-based sorting that defines the cohort has a consequence for the present study, documented in the Results, namely that resident Kupffer cells are largely absent from it. When the replication was pre-registered, only the per-donor metadata (aetiology, tissue of origin, and sequencing depth) had been inspected. No expression value had been read. The pre-registration states this explicitly so that the confirmatory status of the test can be audited.

**GSE326201**, the second confirmatory cohort, comprises eighteen 10x Genomics single-cell libraries of paired tumour and adjacent non-tumour liver from ten donors with HCC, of whom eight contributed complete pairs. The depositors processed them with Cell Ranger v6 into filtered feature-barcode matrices. In the Gene Expression Omnibus the series is linked to Neo et al. (2026), whose own analysis concerns natural killer cells and not macrophages, and whose author list overlaps the series contributors. The series title indicates a separate aetiological analysis that may not yet have appeared. The accession is therefore cited together with the linked publication, without treating that publication as its primary report. The deposited matrices contain integer counts, so, unlike GSE245906, no normalisation had to be inverted. Of particular importance here, the series description makes no mention of CD45 selection or of any immune enrichment. This is the property that the failure of the first replication had identified as necessary. The presence of hepatocytes was confirmed after retrieval and is reported in the Results. Quality control retained 89,489 of 96,447 cells. As with GSE245906, nothing beyond the series metadata had been inspected when the replication was pre-registered.

A further cohort, GSE151530, was examined during cohort selection and excluded. Its HCC population is hepatitis C-dominated (13 of 25 donors) and therefore unsuited to the aetiology contrasts of interest. Its per-donor aetiology assignments, reconstructed from the originating supplementary table, are retained as a supplementary resource (Ma et al., 2021).

### Supplementary Methods S2. Retrieval and recovery of counts from GSE245906

Supplementary matrices were obtained from the Gene Expression Omnibus and verified by archive integrity check before use. The GSE245906 matrix is distributed under a filename designating it as processed count data. On inspection, however, it contained non-integer values bounded above by 8.75, consistent with the log-normalised data representation produced by Seurat and not with unique molecular identifier (UMI) counts. Ambient correction, counts-per-million (CPM) scaling, and UMI-share weighting all presuppose counts. The original integers were therefore recovered by inverting the normalisation exactly, as

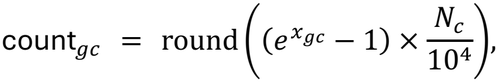

where x_gc_ denotes the deposited value for gene g in cell c and N_c_ the total UMI count for that cell as recorded in the deposited metadata. To validate the inversion, every recovered value was required to fall within 0.01 of an integer. Across all 96,229 cells, not one non-zero value failed this criterion. The deposit had thus been generated by LogNormalize with a scale factor of 10⁴, and no information had been lost. The matrix is dense and occupies 1.8 GB compressed, so it was streamed in a single pass and reduced on the fly to a curated 69-gene panel together with per-sample gene sums. The full matrix never had to be materialised.

Where quality control was performed in-house, cells were excluded on standard thresholds of detected features, total counts, and mitochondrial fraction. The thresholds and resulting cell counts are given per dataset in the pre-registrations.

### Supplementary Methods S3. Clustering by cohort, and the discarded absolute labelling rule

For GSE136103 and GSE149614, cells were normalised, scaled, and integrated across donors with Harmony before graph-based clustering in Seurat (Hao et al., 2024) (Korsunsky et al., 2019). Mononuclear phagocyte clusters were then subclustered a second time to resolve KC, TMo, and SAM. For GSE202379 the authors’ annotation was used unmodified. Clustering was not repeated for GSE245906, because the 1.8 GB dense matrix exceeded the available memory, and this is a logged deviation. The depositors’ own seurat_clusters partition at resolution 0.5 was labelled by lineage instead. Since another party fixed that partition before these data were examined, the substitution narrows analyst latitude and does not widen it, although it inherits the depositors’ choice of resolution. For GSE326201, clustering was performed in-house on the same footing as the primary cohorts, with Harmony integration over donor followed by graph-based clustering. The resulting partition was labelled by the same comparative lineage rule.

Lineage labelling of those clusters followed a comparative rule. For each cell, a score was computed per lineage set as the mean of log(1 + CPM/100) across set members. The scores were standardised across all cells, each cell was assigned to the set attaining its maximum, and a cluster took the label of the set holding a majority of its cells. An earlier absolute rule, which thresholded the proportion of cells detecting at least one marker of a set, was discarded before any iron gene was examined. The median depth was 6,137 UMI per cell, and 10,202 among the macrophages eventually labelled. At such depths nearly every cell detects at least one of seven T and natural killer markers from background alone. Under the absolute rule, nine of twenty-two clusters consequently scored 1.00 for that lineage and 0.35 for mononuclear phagocytes at the same time. The comparative formulation, by contrast, cancels background that elevates all sets equally. Four clusters totalling 14,174 cells were labelled macrophage. Dendritic, B, mast, and T/NK clusters separated cleanly, and two ambiguous clusters were excluded conservatively.

### Supplementary Methods S4. Domain checks for the ambient correction, by cohort

The estimate was constrained to [0,0.5]. Such a constraint, however, can mask misspecification as well as bound it, and the constrained estimator must accordingly be checked against its own domain before use. In the three primary cohorts the unconstrained estimate lay within the unit interval. The bound was reached in a minority of samples, namely 28 of 59 in GSE202379 (median ρ 0.468), 10 of 29 pseudobulks in GSE136103 (median 0.361), and 4 of 18 macrophage pseudobulks in GSE149614 (median 0.227). The correction was therefore retained, and its incompleteness is reported as a limitation. In GSE245906, by contrast, the unconstrained estimate ranged from 2.0 to 7.5 in all twenty samples. Since ρ denotes a proportion, these values are inadmissible. The explanation is structural and not numerical. The cohort is CD45-sorted and contains essentially no hepatocytes, so the per-sample soup is itself immune-cell RNA and offers no anchor. Macrophages, meanwhile, express the panel genes above the sample mean, with SERPINA1, a genuine myeloid transcript, alone contributing 53% of panel signal. Ambient correction was therefore disabled for that cohort. This decision rested solely on the domain violation and was reached without reference to any iron-gene effect size. The corrected analysis is nonetheless reported as a sensitivity, and the one quantity whose sign depends on that choice is identified as such.

GSE326201 violated the domain in the same direction but far less often. Its unconstrained estimate exceeded unity in 3 of 30 pseudobulks, reaching 3.43. The pre-registration for this cohort had made the handling of ambient correction conditional on this very behaviour. Under that rule the uncorrected counts were taken as primary and the corrected analysis was reported as a sensitivity, and enabling the correction changed no verdict. The violation is milder here than in GSE245906, which fits the structural explanation above, since this cohort retains hepatocytes and thus a soup anchor.

### Supplementary Methods S5. Specification of the post hoc labelling-rule and bootstrap analyses

Two analyses were added after the manuscript had been drafted. They responded to two observations, that Definition U carries free parameters (its marker panel and its threshold) that had not been varied, and that composition shares had been reported without intervals. Both analyses are post hoc and are identified as such wherever they are cited. Each was specified in a dated document before it was run. Each document records what had already been seen, namely the shares under Definitions K and U in GSE149614 and the point estimates in the remaining cohorts.

The first analysis examined a family of labelling rules in GSE149614. These were applied to the same macrophages, pseudobulks, ambient correction and decomposition as Definition U, so that only the rule differed. The family comprised fourteen per-cell rules. They required detection of at least one, two, three, or all four of the panel markers, or used each three-marker panel (omitting one marker in turn) at thresholds of one and two, or required detection of CD5L or TIMD4, and of both. Alongside these sat a cluster-level majority vote of Definition U (θ = 0.5) and a hybrid that labelled as resident only those cells meeting Definition U within a cluster labelled resident under Definition K. Four decision rules were fixed in advance for SLC40A1. (1) Omitting VSIG4 would be taken to confirm its contamination of Definition U if it raised the share by more than 0.15 with a paired interval excluding zero. (2) Definition U would be called stable to its panel only if every three-marker panel at threshold two lay within 0.15 of its share. (3) The contrast between the definitions would be described as one of granularity under a common panel only if the cluster-level majority vote reproduced the share of Definition K to within 0.15. (4) The response to the threshold would be described without a decision criterion.

The second analysis attached donor-bootstrap intervals to the composition shares of SLC40A1, FTL, HMOX1, and CD163 under both definitions, in every cohort in which a decomposition had been computed. In the paired cohorts, the share was taken as the ratio of the mean composition component to the mean total difference across donors, and donors were resampled with replacement. GSE136103 is unpaired. There, donors were resampled within each condition and the decomposition was recomputed from the group means, as in the primary analysis. Five thousand replicates were drawn, and percentile intervals are reported. Within a cohort, the same resampled donor sets served both definitions, so the difference between their shares carries a paired interval. The reporting rule for ratios was applied unchanged, meaning that a share was interpreted only where the interval for the total difference excluded zero. One further rule was fixed in advance. The statement that the spread across definitions reflects the definition, and not sampling error, would be retained only where each share’s interval was narrower than the paired difference. It was recorded at the time that this rule was already known to fail for SLC40A1 in GSE149614. Some per-donor components had not been saved by the original analyses, namely those of Definition K in GSE245906 and the pseudobulks of Definition U in GSE136103. These were regenerated by the original scripts, extended only to save them, and the published point estimates were reproduced before the bootstrap was run.

### Supplementary Methods S6. Calibration of share intervals and of the sign-flip test by simulation

This analysis was added after the intervals of S5 had been computed and is post hoc. It was specified in a dated document before any simulation code was written (archived with the code), and that document recorded what had already been seen. In particular, the signal-to-noise ratio of the GSE149614 ferroportin difference, the absolute mean total difference divided by its standard error across eight donors, was known to be about 2.7.

The bootstrap and the sign-flip test operate only on the per-donor pairs of composition component and total difference, so the simulation generated those pairs directly. Each synthetic donor received a composition and a state component, and their sum was the total. Means were set by the true share and by the signal-to-noise ratio, and the covariance was taken from the observed per-donor components under Definition K or under Definition U. Three generators were used, namely a bivariate normal, a bivariate t with three degrees of freedom scaled to the same covariance, and resampling of the eight observed centred residuals with 10% Gaussian jitter. The grid crossed five donor numbers (4, 6, 8, 12 and 20), true shares of 0, 0.5 and 1 together with the two observed values (0.977 and 0.552), five signal-to-noise ratios defined at eight donors (1, 2, 2.75, 4 and 6), both covariance sources and all three generators. A further set generated composition components under both rules jointly with a common total, to calibrate the paired difference. Each of the 650 cells held 2,000 synthetic cohorts, and each cohort was bootstrapped 2,000 times.

Four 95% intervals were compared, namely the percentile interval used in the manuscript, the bias-corrected and accelerated interval, a bootstrap-t interval with delta-method standard errors, and the Fieller interval. The decision rules were fixed in advance. With eight donors and settings matching GSE149614, coverage of the percentile interval below 90% would have required every share interval to be replaced. Coverage of 90–94% required a statement of the simulated coverage, and coverage of 94% or more required no change. The observed coverage was 93.0% for a share under both the normal and the resampling generators, and 91.6% for the paired difference, so the intervals were retained and the coverage is stated in the Methods. Coverage rose with donor number, from 86.0% at four donors to 93.0% at eight and 94.0% at twelve. It was lowest, at 86.0%, where the true share was zero and the residuals were skewed. Interval methods other than the percentile did no better at eight donors, except the Fieller interval, which over-covered at about 97% and was unbounded in 23–34% of cohorts like GSE149614. A rule to derive a minimum signal-to-noise ratio for interpreting a share was also fixed in advance. It proved uninformative, because coverage did not fall monotonically as the signal weakened, and the existing reporting rule was kept. The exact sign-flip test rejected at 3.5–5.8% under the normal and t generators at α = 0.05, and at up to 8.2% when residuals were resampled from the skewed observed data.

Fieller intervals for the observed paired differences in GSE149614 were computed after the simulation results had been seen and were not part of the specification. For each donor, the total difference was taken as the mean of its values under the two rules. Taking either rule’s value instead moved the bounds by at most 0.06, except the upper bound for FTL, which ranged from 2.16 to 3.47.

### Supplementary Methods S7. Attenuation of the composition component by per-cell labelling errors

This analysis is post hoc to the rule family of S5. Take a reference partition of the compartment, in each condition c, into a resident subset with UMI share π_c_ and the remainder, with expression e_R,c_ and e_O,c_ in CPM and gap g_c_ = e_R,c_ − e_O,c_. With two subsets, the Kitagawa composition component is (π_T_ − π_N_) · ½(g_N_ + g_T_). A labelling rule assigns each cell to a labelled resident group or not. Its sensitivity a_c_ is the share of resident UMIs it labels resident, and its false-positive rate b_c_ the share of remaining UMIs it labels resident. The single assumption is that, within each reference subset and condition, labelled and unlabelled cells have the same CPM for the decomposed gene.

The labelled share is then π̂_c_ = b_c_ + J_c_ π_c_, with J_c_ = a_c_ − b_c_. The labelled resident group has purity a_c_ π_c_ / π̂_c_, and the unlabelled group contains a share (1 − a_c_) π_c_ / (1 − π̂_c_) of resident UMIs. The observed gap is the reference gap scaled by the difference of those two quantities, which simplifies to κ_c_ = J_c_ π_c_ (1 − π_c_) / [π̂_c_ (1 − π̂_c_)]. Because the total difference does not depend on the labels, the composition component under the rule is (π̂_T_ − π̂_N_) · ½(κ_N_ g_N_ + κ_T_ g_T_), and the share scales by the ratio of this component to the reference one.

For 0 ≤ b < a ≤ 1, κ_c_ lies in (0, 1]. The difference π̂(1 − π̂) − Jπ(1 − π) equals b(1 − b) − 2bJπ + J(1 − J)π², a quadratic in π with non-negative leading coefficient and discriminant −4bJ(1 − a), which is not positive. When a and b are the same in both conditions, π̂_T_ − π̂_N_ = J(π_T_ − π_N_), so the component is the reference component multiplied by J and by a weighted mean of the κ_c_. Where the gaps share a sign, its magnitude is therefore at most J times the reference. When the rates differ by condition, π̂_T_ − π̂_N_ = J_T_ π_T_ − J_N_ π_N_ + (b_T_ − b_N_). Where the subset is lost in the contrasted condition, the magnitude of this weight change rises with a_N_ in proportion to π_N_ and falls with b_T_ in proportion to 1 − π_T_. It moves with a_T_ and b_N_ only in proportion to π_T_ and 1 − π_N_, which are small in that case.

Three numerical checks were run (seed 20261217). Against explicit mixtures at 10⁶ random parameter sets, the closed form erred by at most 2.3 × 10⁻¹¹ CPM. In 200 simulations of 3,000 Poisson-sampled cells per condition, with labels drawn independently of expression, the median error was 0.0002 of the reference component, and the residual reflected sampling within the cross-classified groups. With equal rates in both conditions, the ratio of the labelled to the reference component never exceeded J. With rates that differed by condition, the labelled component exceeded the reference in 7.4% of random parameter sets in which the subset was lost. Among those, 90% had more false positives in the reference condition than in the contrasted one.

The comparison with data was specified in a dated document before it was run. In GSE149614, the macrophages, donors and fifteen non-reference rules of S5 were used, with the cluster rule as reference. Per donor and condition, cells were cross-classified by reference subset and by rule, and UMI and gene counts were summed in each of the four groups. The observed component under a rule came from these sums. The predicted component used the same UMI sums but replaced each group’s gene count by its UMIs multiplied by the CPM of its reference subset, which is the closed form with the measured rates. Shares were the mean component across donors divided by the mean total difference. Counts were left without ambient correction and without a cell minimum, so that observed and predicted components were computed on identical counts. The rule was fixed in advance that a Spearman correlation of at least 0.90 between predicted and observed SLC40A1 shares, with no rule in error by more than 0.10, would license the statement that the range across rules is predicted by the error rates. A correlation of at least 0.70 alone would license “largely predicted”, and a lower one would keep the formula out of the Results.

The correlation was 0.968 and the largest error 0.256, for the rule requiring CD5L or TIMD4, so the intermediate statement applies. Every non-identical rule had an observed share above its prediction. For FTL, HMOX1 and CD163 the correlations were 0.893, 0.989 and 0.971, with largest errors of 0.709, 0.137 and 0.096. Two additions were made after these results had been seen. With the ten-cell minimum of S5, the reference share rose from 0.843 to 0.991, the observed shares matched those of S5 to within 0.060, and the SLC40A1 correlation and largest error were 0.979 and 0.247. The difference in the reference share arose from donors with one to three resident-cluster cells in tumour, whose expression the minimum replaces by that of adjacent liver. To locate the shortfall, SLC40A1 expression was tabulated by label within each reference subset, pooling the eight donors. In tumour, non-resident-cluster cells labelled resident expressed 1,135 CPM under Definition U and 1,506 CPM under the rule requiring CD5L or TIMD4, against 671 and 592 CPM for the unlabelled cells of the same clusters. The assumption of the closed form therefore fails in one direction, which explains why it overstates attenuation for every rule. The data do not show whether those cells are resident-like cells that the clusters missed or cells in transition.

### Supplementary Methods S8. Semi-synthetic test of the leakage-inversion trade-off

This analysis is post hoc to R8. Its design, four predictions and decision rules were written and frozen on 17 December 2026, before the simulation code existed, and the record is kept with the code. Cells were the 8,276 macrophages (eleven clusters) of the eight GSE149614 donors with both tissues, with raw counts. Truth was the original annotation: cells of clusters 0, 7 and 15 were resident and the rest were not. Markers played no part in selecting cells, so that their natural detection pattern, including VSIG4 in tumour-associated macrophages, was kept.

Each cohort was drawn without replacement and without duplicating cells. Per donor, a fraction s_R_ of the resident tumour cells was kept (1, 0.5 or 0), and the tumour share of the donor’s cells was set to t (0.3, 0.5 or 0.7) by randomly thinning whichever tissue was in excess. Ten cohorts were drawn for each of the nine combinations. Each cohort was log normalised, reduced to 30 principal components on 2,000 variable genes and integrated at five levels: none, Harmony by donor (as for the discovery data), and Harmony by donor and tissue with a tissue θ of 0.5, 2 or 4 (donor θ 2). Louvain clustering followed at resolutions 0.3, 0.6, 1.0 and 1.5. A cluster was labelled resident when at least half its cells met Definition U. Shares came from the Kitagawa decomposition of S5, on counts without ambient correction and with the ten-cell minimum per subset. Adjusted mutual information followed Vinh et al. (2009) with the maximum normaliser, and the implementation reproduced the observed values of 0.1313 and 0.1595. Across 25,545 clusters, inverted status agreed with w > w* in every case except fourteen exact ties at F = θ.

The rules were as follows. A Spearman correlation between AMI and inversion loss of −0.30 or below, with higher median loss in the lowest than in the highest AMI tertile, would support the trade-off. A negative correlation above −0.30 would support it weakly, and a non-negative one would not. Among runs with more than 5% loss, a cluster-label share below the true share in at least 90% would support the one-directional bias. A loss above 10% in more than a quarter of runs with AMI below 0.05 would place inversion in the range regarded as safe. Higher median loss at s_R_ = 0 than at s_R_ = 1 would extend the per-cluster property of R8 to cohorts.

The correlation was −0.27, with median loss 0.0033 in the lowest tertile and 0.0008 in the highest, so the trade-off was weakly supported. Of 196 runs with more than 5% loss, 98.0% had a cluster-label share below the true share. No run had an AMI below 0.05 (minimum 0.054), so the third rule could not be applied. Median loss was 0.0015 at s_R_ = 0 and 0.0022 at s_R_ = 1, so the fourth prediction failed, and R8 states the property for single clusters only. Inversion loss was concentrated where the tumour share was 0.7 (above 5% in 21% of runs, against under 1% at 0.3) and at the strongest tissue integration (23% of runs).

One analysis was added after these results had been seen. The difference between the cluster-label and true shares had a median of −0.24 (interquartile range −0.34 to −0.10) and was positive in 5.8% of runs. It correlated with AMI (ρ = 0.66) and with the fraction of non-resident cells given a resident label (ρ = −0.53) more strongly than with inversion loss (ρ = −0.36). By integration level its median was −0.09, −0.08, −0.25, −0.29 and −0.43. The cohorts derive from one dataset and one set of clusters, so they test the algebra under realistic expression and realistic clustering, not its generality across tissues.

## Notes

https://doi.org/10.5281/zenodo.25315416

### Competing Interest Statement

The authors have declared no competing interest.

