## Supplementary material for "How much composition explains depends on how the subset is labelled: marker specificity, label inversion and protocol in a re-analysis of macrophage iron handling in human liver": Supplementary_Methods.docx

These sections give the detail behind five subsections of the Methods. The Methods state each procedure and its consequences and refer here for the specifics. Nothing here alters a reported result.

$$\text{count}_{gc} = \mathrm{round}\left( \left( e^{x_{gc}}-1 \right)\times\frac{N_{c}}{{10}^{4}} \right),$$

where $x_{gc}$ denotes the deposited value for gene $g$ in cell $c$ and $N_{c}$ the total UMI count for that cell as recorded in the deposited metadata. To validate the inversion, every recovered value was required to fall within 0.01 of an integer. Across all 96,229 cells, not one non-zero value failed this criterion. The deposit had thus been generated by LogNormalize with a scale factor of ${10}^{4}$, and no information had been lost. The matrix is dense and occupies 1.8 GB compressed, so it was streamed in a single pass and reduced on the fly to a curated 69-gene panel together with per-sample gene sums. The full matrix never had to be materialised.

The labelled share is then π̂_c = b_c + J_c π_c, with J_c = a_c − b_c. The labelled resident group has purity a_c π_c / π̂_c, and the unlabelled group contains a share (1 − a_c) π_c / (1 − π̂_c) of resident UMIs. The observed gap is the reference gap scaled by the difference of those two quantities, which simplifies to κ_c = J_c π_c (1 − π_c) / [π̂_c (1 − π̂_c)]. Because the total difference does not depend on the labels, the composition component under the rule is (π̂_T − π̂_N) · ½(κ_N g_N + κ_T g_T), and the share scales by the ratio of this component to the reference one.

For 0 ≤ b < a ≤ 1, κ_c lies in (0, 1]. The difference π̂(1 − π̂) − Jπ(1 − π) equals b(1 − b) − 2bJπ + J(1 − J)π², a quadratic in π with non-negative leading coefficient and discriminant −4bJ(1 − a), which is not positive. When a and b are the same in both conditions, π̂_T − π̂_N = J(π_T − π_N), so the component is the reference component multiplied by J and by a weighted mean of the κ_c. Where the gaps share a sign, its magnitude is therefore at most J times the reference. When the rates differ by condition, π̂_T − π̂_N = J_T π_T − J_N π_N + (b_T − b_N). Where the subset is lost in the contrasted condition, the magnitude of this weight change rises with a_N in proportion to π_N and falls with b_T in proportion to 1 − π_T. It moves with a_T and b_N only in proportion to π_T and 1 − π_N, which are small in that case.
